# Human memory phenomena emerge in task-trained models

**DOI:** 10.64898/2026.12.23.776370

**Authors:** Lucas Gruaz, Aude Maier, Johanni Brea

## Abstract

Human memory shows a rich set of reproducible phenomena, from false memories to serial position effects, which are usually studied separately, with different experiments and different models. We ask whether these phenomena can arise together in a single model trained to perform memory tasks, and under which conditions each of them emerges. We introduce a framework spanning classical cognitive models and modern machine learning architectures, built around a recurrent working memory and an associative episodic memory. Models were trained on sequences with tunable input statistics (schematic structure, temporal structure, partial observability), using tasks such as recognition, cued recall and recall of temporal neighbors. They were tested on standard paradigms in human memory research to assess the qualitative emergence of nine phenomena. We found that all nine phenomena can coexist in a single model, and that the conditions for emergence vary across phenomena. Perceptual similarity, conjunction errors, set size and fan effects emerged in every architecture and training regime we tested. Semantic false memories emerged from input statistics alone, while contiguity, primacy, recency and repetition emerged either from constrained architectures or from flexible architectures trained in structured environments. Notably, most phenomena persisted even when accuracy was close to perfect. These results suggest that some human memory phenomena may be understood as adaptations to the structure of the environment rather than as failures of memory, and provide concrete candidates for such environmental constraints. More broadly, they show how task-trained models can complement classical cognitive models, to capture many phenomena at once and to explore the conditions for their emergence.

## Introduction

The human brain is the product of millions of years of evolution, further shaped over each individual’s lifetime by learning from experience. The resulting memory system is remarkably effective, yet it fails in characteristic ways that most of us know from daily life. We remember the gist of a conversation, but when asked for the exact words, we fill in details from common sense; for example, we can be certain that someone said something they only implied (semantic false memories). When we lose our keys, we retrace our steps, because recalling one moment tends to bring back the moments around it (contiguity). We forget who told us a piece of news, or attribute one friend’s remark to another (conjunction errors). Such phenomena have been characterized in controlled experiments, and have shaped our understanding of how human memory works [1, 2]. In this study, we consider nine of them (Table 1). Some concern *what* is stored: people falsely recognize items that are perceptually similar [3, 4] or semantically related [5, 6] to studied ones, or that recombine their features [7–9]. Others concern *how much* is stored: accuracy declines with the number of studied items [10–12], repetition improves memory [12, 13], and pairs are falsely recognized more often when one item was studied with many partners (fan effect) [14, 15]. Others concern *when* information is stored: items studied close in time are retrieved together (contiguity) [16–18], and items at the start and end of a list are remembered better (primacy and recency) [2, 19, 20]. These nine phenomena cover different kinds of effects, are robustly replicated and generalize across protocol variations, which makes them good tests for models of memory [21].

**Table 1.** Description of all phenomena considered. Lists of experimental works reporting each phenomenon are shown in Table 7 and Table 8.

| **Phenomenon** | **Description** |
|---|---|
| Perceptual similarity | Cues that are perceptually similar to studied observations are more likely to be falsely recognized. |
| Semantic false memories | Cues that are semantically related to studied observations are more likely to be falsely recognized. |
| Conjunction errors | Cues that are combinations of features from studied observa-tions are more likely to be falsely recognized. |
| Fan effect | Cues that are associated with many studied observations are more likely to lead to false recognition. |
| Set size | Larger sets of studied observations lead to lower accuracy. |
| Contiguity | Observations that are studied in close temporal proximity are more likely to be recalled together. |
| Primacy | Observations presented at the beginning of a study list are more likely to be recalled. |
| Recency | Observations presented at the end of a study list are more likely to be recalled. |
| Repetition | Observations that are repeated during study are more likely to be recalled. |

Historically, memory phenomena have been explained by constructing dedicated computational models, each built for a specific effect or family of effects. For instance, contiguity and recency effects are typically explained by a slowly drifting context [22, 23], while similarity effects are captured by comparing a cue with all stored traces [24–28]. These models are tractable: with few parameters and explicit mechanisms, they can be analyzed precisely and tested under different conditions. But they are narrow, usually restricted to the specific tasks and input formats they were designed for. Covering a wide range of phenomena has been a goal for a long time [29, 30], typically pursued by adding mechanisms or task-specific variants, as for SAM [31, 32], CMR [33, 34], and ACT-R [35]. In all these cases, the mechanisms are chosen and the parameters fit to the data, whereas the human memory system is shaped by experience and ecological pressures. These models therefore do not explain how and why such mechanisms could have emerged.

Another line of work derives memory behavior from optimization instead of designing it by hand. For example, rational analyses derive memory behavior as the optimal solution to a task, given the statistics of the environment [36] or the constraints of a memory model [37]. Generative models produce typical memory distortions from learned input statistics [38, 39]. Task-trained networks are trained to perform a memory task, such as prediction of next observation or free recall, and then tested for human-like behavior [40–43]. Here, phenomena are not targeted by training: they emerge. This allows us to relate them to the training procedure that produced them, which might provide explanations for their presence in humans [44]. However, each model is generally trained on a single task and input format, and captures only a few phenomena. Broader coverage has come from much larger models: large language models show several memory phenomena [45], and fine-tuning them on human data allows us to predict behavior across many experiments [46]. These models are broad, but they are too large to analyze precisely, and the latter are fit to the very behavior they reproduce, limiting their interpretability [47]. Existing approaches thus offer complementary strengths: tractability, learning from experience and broad coverage. Yet, no single model provides all three.

We therefore ask two questions. First, can a single tractable model that learns from experience exhibit all nine phenomena, with a fixed set of parameters? Human memory is one system, in which all these phenomena arise together. Reproducing them in one model requires mechanisms that are compatible with each other, which is more constraining than modeling each separately. Second, under which conditions does each phenomenon emerge? Answering this question would help explain *why* human memory shows these phenomena. In humans, we only observe the end result of a memory system shaped by evolution and development, which makes it difficult to trace the origin of each phenomenon [44]. In simulations, by contrast, the model and its training procedure can be varied, which makes it possible to isolate factors sufficient for each phenomenon to arise.

Answering these questions requires studying these phenomena within a common setting. Building such a setting is difficult, because it must reproduce the heterogeneous experiments in which the phenomena were established, in terms of tasks and stimulus formats (images, words, pairs), while remaining simple and abstract enough to be interpretable and computationally tractable.

To this end, we propose a framework built around three factors that jointly determine a trained model’s behavior [44, 48, 49]: its architecture, its training tasks and the statistical properties of its training inputs. *Architecture:* we propose a unified model space, composed of a recurrent working memory and an associative key-value episodic memory, which expresses classical cognitive models and machine-learning architectures in a common notation. *Tasks:* we propose a modular training setup that combines several memory tasks, such as recognition, reconstruction from partial cues and retrieval of temporal neighbors. *Inputs:* we propose an abstract input format that represents observations of varying complexity, such as images and paired associates, gives precise control over input statistics (schematic structure, temporal structure and partial observability), and expresses standard experimental paradigms so that trained models can be tested like human participants.

We found that all nine phenomena can coexist in a single model, in two settings that reach this result in different ways. In a temporal context model, most phenomena follow from constraints built into the architecture. In a generic model combining working and episodic memory, they emerge from training in a structured environment. More generally, the conditions for emergence differed across phenomena: perceptual similarity, conjunction errors, the fan effect and set size emerged in all scenarios we considered; semantic false memories emerged from the input statistics; and contiguity, primacy, recency and repetition depended on specific architectural constraints or environment structure. Several phenomena classically modeled with hand-built mechanisms can thus arise from the tasks and environment a memory system is trained on. This points towards using task-trained models as a complementary approach to classical cognitive models, to capture many phenomena simultaneously and uncover the conditions leading to their emergence.

## Results

### Framework

We consider a setting where a memory model receives a sequence of study observations, followed by a recall cue, and produces an output to solve the task specified by the cue (Fig 1A). Three aspects of this setup can be varied independently to shape the behavior of the memory system: the architecture of the memory model, the statistics of the input sequences, and the training tasks that define what the model is trained to perform. Each is addressed in the following sections. We evaluated trained models by testing whether they exhibit memory phenomena observed in humans. By varying these three components, we explored the conditions under which each phenomenon emerges.

**Fig 1.**
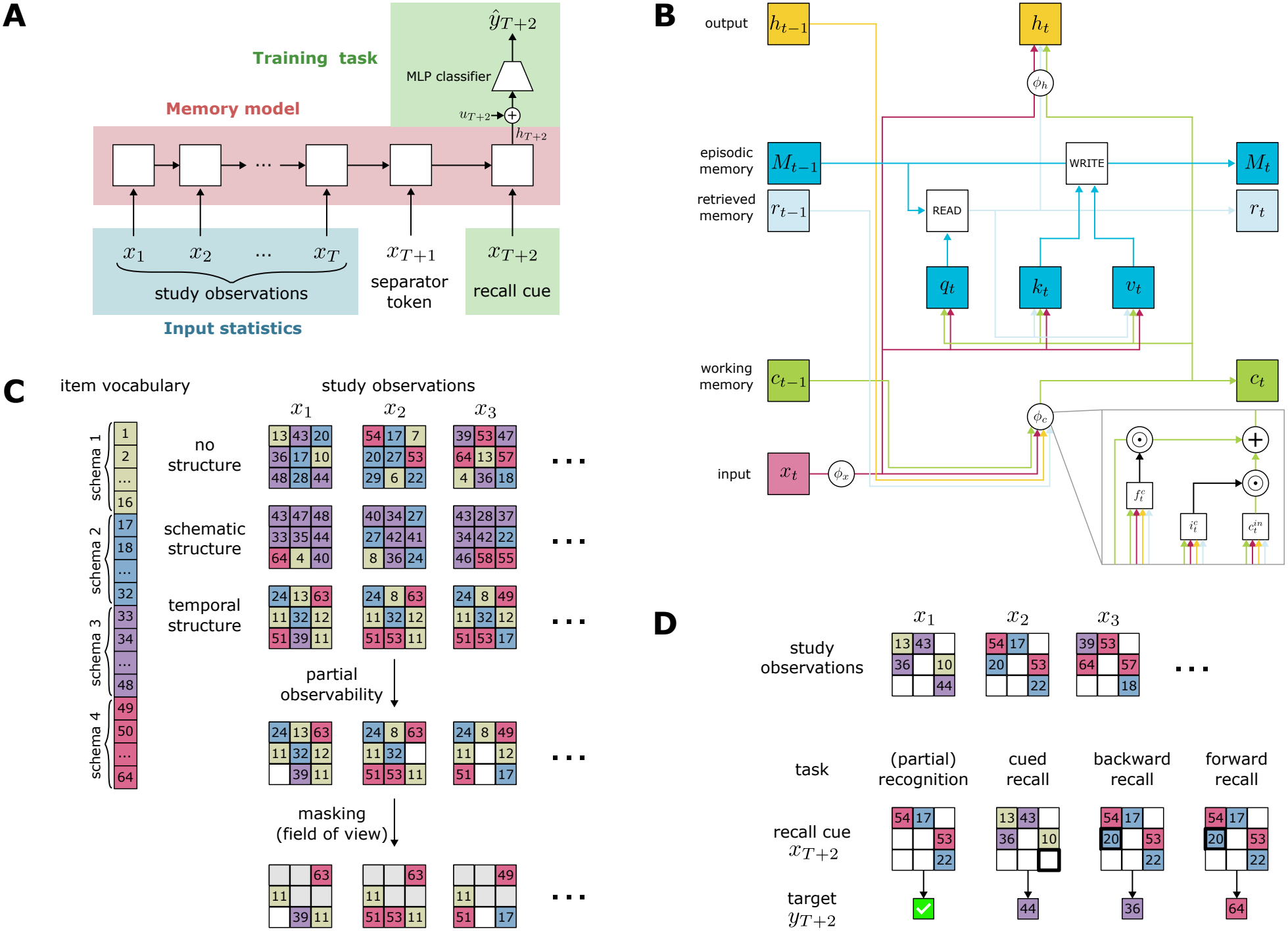
Overview of the framework. A. Training setup. Input sequences consist of a study list followed by a fixed separator and a recall cue. Each input is embedded and processed by a memory model. During recall, the memory output *h*_*T* +2_ is combined with a task indicator *u*_*T* +2_ and fed to an MLP classifier that produces an output *ŷ*_*T* +2_. All components are trained end-to-end. The main configurable components are the memory model, the input statistics, and the training tasks. **B. Memory model architecture**. The observation *x*_*t*_ is embedded and integrated into a working memory vector *c*_*t*_. Both *x*_*t*_ and *c*_*t*_ are used to compute keys and values written to an episodic memory store *M*_*t*_, as well as a query used to retrieve a vector *r*_*t*_. The final memory output *h*_*t*_ is computed from *x*_*t*_, *c*_*t*_, and *r*_*t*_. Arrows show typical dependencies between variables, ⊙ denotes element-wise multiplication. **C. Input format**. Each observation consists of a set of *K* co-occurring items drawn from a finite vocabulary. We considered four main input regimes: (i) no structure, where items are sampled uniformly; (ii) schematic structure, where the vocabulary is partitioned into schemas and sampling is biased toward a dominant schema per sequence; (iii) temporal structure, where consecutive observations share a fraction of items; and (iv) temporal structure and partial observability, where some parts of the input sequence might be unobservable and must be reconstructed from neighboring views. Finally, a global random mask is applied, removing a subset of the *K* items consistently across all timesteps; these masked positions are irrelevant for this sequence. **D. Training tasks**. Following the study sequence, a recall cue is provided as input along with a task indicator representing one of four possible tasks: recognition (identify whether a cue appeared in the study sequence), cued recall (recover the item at a specified position from a partial cue), backward recall (recover the item preceding a given cue), and forward recall (recover the item following a cue). Models can be trained on any subset of these tasks.

### Memory models

In the literature, each study typically proposes its own model, sometimes with its own notation [40–43]. Each proposal then looks like an isolated contribution, and it is unclear whether conclusions drawn from one architecture would generalize to another. To address this, we defined a model space that expresses both classical cognitive models and machine-learning architectures in a common notation (Fig 1B). The main components are: (i) the **input** *x*_*t*_: the observation at time *t*; (ii) the **working memory** *c*_*t*_ (WM): a recurrent state that accumulates information over time, which can represent the cell state of an LSTM or the context representation in TCM [22] or EGO [50]; (iii) the **episodic memory** *M*_*t*_ (EM): an associative memory storing associations between keys *k*_*t*_ and values *v*_*t*_, which can be queried with a vector *q*_*t*_; and (iv) the **memory output** *h*_*t*_. Key-value memory stores are typically used in Transformers [51] and other machine learning models [52–58], and have also been related to hippocampal memory [45, 59–64].

#### Models considered in this work

Many existing models can be expressed in this notation (see Models detailed, Table S1). In our experiments, we considered four families of models, each covering a different region of the model space. Models within a family can differ in many implementation details. To compare families directly, our main results focus on a simple representative of each (Table 3), and variants within a family are compared in the supplementary analyses, referenced below.

- **Working-memory-only models**. Without an episodic memory, these models can store information from previous timesteps only in their working memory. Classical recurrent networks such as the LSTM [65] and GRU [66] belong to this family. Our representative is WM-only; it is compared with other members of this family in Fig S5.
- **Episodic-memory-only models**. Without a recurrent working memory, these models store and retrieve past information only through their episodic memory. Models such as the Transformer [51], linear transformers [67, 68] and the mLSTM [56] belong to this family. Our representative is EM-only; it is compared to Transformers in Fig S7.
- **Models with learned working and episodic memory**. These models contain both memory components, and their mechanisms are left flexible and learned during training. This family includes the models of [40–43, 55]. Our representative is WM+EM in Table 3.
- **Temporal context (TC) models**. These models also contain both memory components, but their mechanisms are largely designed by hand. The working memory is a temporal context that drifts slowly as new inputs arrive, and the episodic memory typically stores associations between items and the context in which they occurred. This family includes TCM [22], CMR [23] and variants [33]. Our representative is TC-cc, a simplified model inspired by TCM: the working memory *c*_*t*_ is a decaying sum of past inputs, and the episodic memory is auto-associative (*k*_*t*_ = *v*_*t*_ = *c*_*t*_). We chose this version because it has the same structure as the other models we consider: it is a special case of WM+EM, where the keys, values, queries and the working memory update are fixed rather than learned. The original TCM and CMR differ from TC-cc in some respects, notably in their use of two memory stores (see Temporal context variants). We compare TC-cc with two more faithful variants, CMR-linear and CMR-softmax, in Fig S6, and show that results remain qualitatively similar. These variants implement the mechanisms of CMR within an architecture with learned input and output layers.

### Input format

Typical experimental paradigms use sequences of independent, unrelated inputs: lists of words, pairs or images. This is useful for testing and isolating specific phenomena, but it does not reflect the environment the brain evolved in. The natural environment is not a random stream of independent, fully observed items: semantically related objects tend to co-occur, successive observations tend to change smoothly, and observers may not have access to all aspects of a scene at every timestep. We hypothesize that a memory system trained under these regularities will learn to exploit or adapt to them, and that several memory phenomena may be a direct consequence of this. To study this, we designed an input format that is simple enough to manipulate precisely, yet flexible enough to capture aspects of these natural regularities and to emulate standard experimental paradigms.

Formally, models observe a sequence of *T* study observations. Each observation *x*_*t*_ consists of a set of co-occurring items drawn from a fixed vocabulary. With this format, we can shape the input distribution by adding different types of structure and regularities, each of which can be independently enabled or disabled (Fig 1C): **schematic structure** partitions the vocabulary into groups of related items that are more likely to co-occur within a sequence; **temporal structure** introduces consistency across timesteps, such that neighboring observations are more likely to share items; **partial observability** (PO) randomly hides parts of an observation, which must then be reconstructed from neighboring observations. Additionally, we use a variable **field of view**, which determines the number of items visible at each timestep for each sequence, replacing the remaining items with mask tokens. This lets us simulate classical experimental paradigms: masking all but one item simulates a list of single items (e.g., lists of words), masking all but two items simulates paired associates, and leaving more items visible models richer inputs such as images or scenes.

We considered different combinations of these structures during training (see Input format detailed). In all cases, the field of view was randomly sampled for each sequence during training, so that models were exposed to all scenarios.

### Training and testing

Models are given sequences of study observations (see Input format), followed by recall cues which determine the tasks that should be performed. The training tasks define the loss against which the model parameters are optimized, and therefore shape the behavior of the model. Ideally, they should reflect the pressures under which biological memory systems were shaped. We considered four candidate tasks, each corresponding to a basic and plausible memory function:

- **Recognition**: deciding, given a (partial) cue, whether a matching observation has been seen before. This is useful, for instance, to recognize a familiar place, a known individual or a threat met in the past.
- **Cued recall**: recovering the missing part of a partial cue. For example, coming back to a place where danger was encountered should bring back the full memory of that encounter.
- **Backward and forward recall**: retrieving the observation that preceded or followed a given cue. Knowing what came before or after an event can support causal learning, prediction and planning.

Each task can be switched on or off independently, so that models can be trained on any single task or on any combination of them (see Tasks detailed). Being able to combine tasks matters for two main reasons. First, memory in the brain is unlikely to have been shaped by a single objective, and previous work has shown that training a network on several tasks changes the representations and behavior it develops [69, 70]. Second, the phenomena we study are measured with different tasks in the human literature (recognition for some, cued recall for others; see Table 7 and Table 8), so a single model can only show all of them if it can solve several tasks.

Models were trained and then tested for the emergence of human phenomena (see Training and testing detailed). We assessed each phenomenon in two complementary ways (see Phenomena assessment): by reproducing the plots typically used in the human literature, which allows direct visual assessment, and by summarizing it with a single effect size (Cohen’s *h*), which allows concise comparisons across models and training settings. For testing, we removed any training-time structure and masking was fixed to match the target paradigm (single items, paired associates, or images). The phenomena we tested for are summarized in Table 1.

### Simulation results

We trained memory models on different tasks and in different input regimes, and tested each trained model for nine memory phenomena (Table 1). We first summarize our main results and takeaways. We then examine three exemplar phenomena, chosen because they span a range of explanations for how a phenomenon emerges.

#### All nine phenomena coexist in a single model

Memory phenomena are typically studied separately, with different paradigms and models. We found that all nine can appear in a single model, at a single training epoch, in two settings (Fig 2): the TC-cc model trained with schematic structure, and the WM+EM model trained with schematic structure, temporal structure and partial observability.

**Fig 2.**
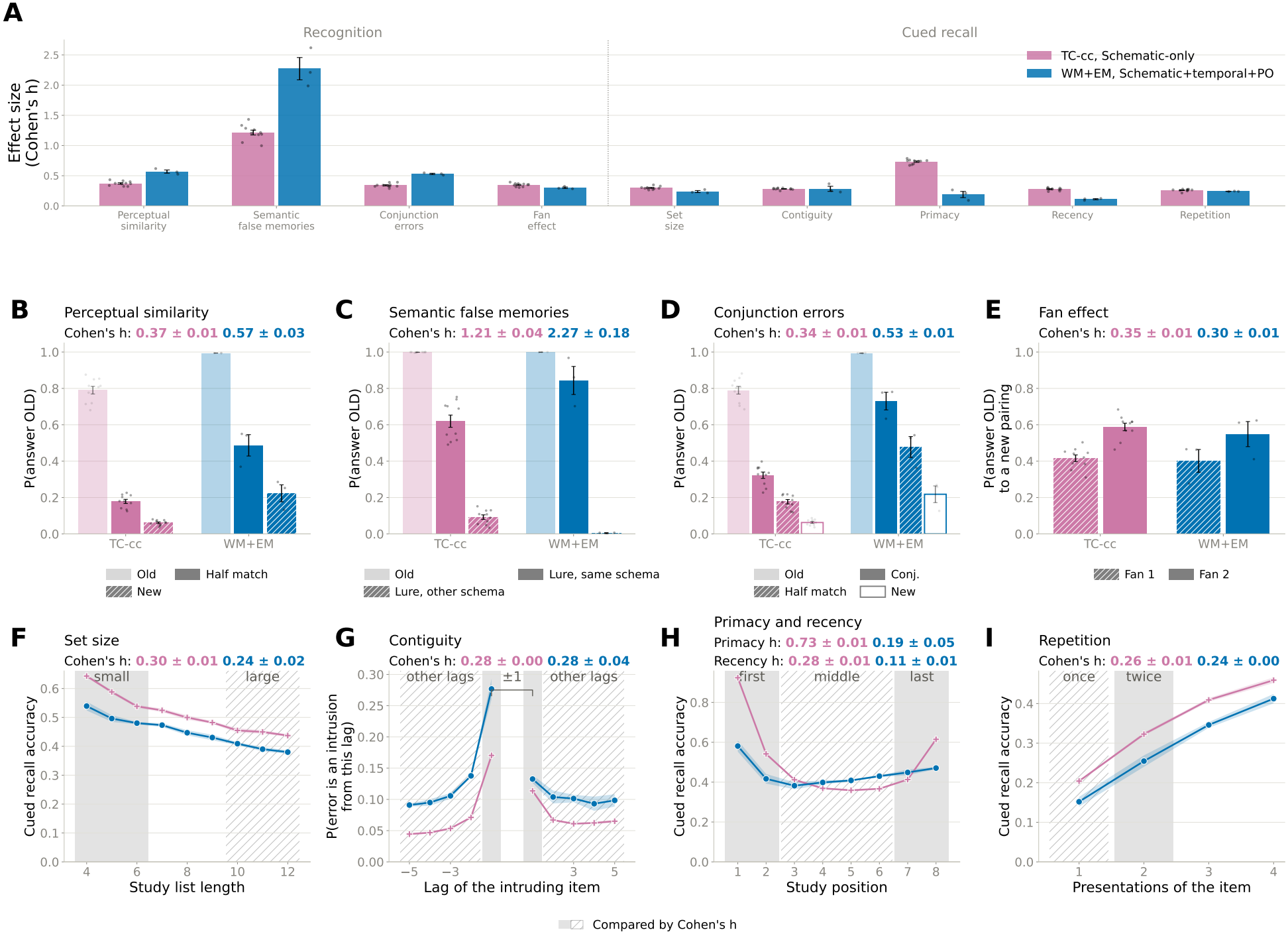
A single model shows all phenomena. **A**. Effect sizes (Cohen’s *h*) of all phenomena for two models: the constrained TC-cc model trained with schematic structure, and the WM+EM model trained with schematic structure, temporal structure and partial observability (both trained on all tasks). All phenomena were measured at the training epoch whose cued recall accuracy was closest to the target accuracy observed in humans (see Training and testing detailed). The experiments were repeated 10 times. Bars show the mean ± SEM over repetitions and dots show single repetitions. At the selected epoch, recognition accuracy was 0.89 (TC-cc) and 0.87 (WM+EM) on average. For the WM+EM model, only 3 repetitions reached the target accuracy in this regime; the results at different accuracy levels are shown in Fig S3. **B**. Perceptual similarity: probability of answering OLD to old, half-matching and new cues. **C**. Semantic false memories: probability of answering OLD to old items, to lures from the same schema as studied items, and to lures from another schema. **D**. Conjunction errors: probability of answering OLD to old, conjunction, half-matching and new cues. **E**. Fan effect: probability of answering OLD to a new pair containing an item associated with one (fan 1) or two (fan 2) other items in the study sequence. **F**. Set size: cued recall accuracy as a function of the study list length. **G**. Contiguity: among cued recall errors, probability that the answer was the study item at a given lag from the cued item. **H**. Primacy and recency: cued recall accuracy as a function of study position. **I**. Repetition: cued recall accuracy as a function of the number of presentations of the item in the study sequence. In B to I, dark and hatched areas indicate values compared by Cohen’s *h* to measure the effect size.

#### Some phenomena are universal, some depend on input statistics

We found that perceptual similarity effects, conjunction errors, the fan effect, and the set-size effect appeared in every scenario we considered (Fig 3). These effects remained under variations of model size (Fig S3, Fig S4), activation function (Fig S9), embedding and readout layers (Fig S16), number of heads (Fig S7), vocabulary size (Fig S8), number of schemas (Fig S10), list length (Fig S14, Fig S15), training tasks (Fig S17, Fig S18), and across other existing architectures (GRU, LSTM: Fig S5, Transformer: Fig S7, CMR variants: Fig S6). These phenomena therefore appear to come for free in trained memory models. They do not seem to be informative about the specific mechanisms underlying memory. Other phenomena, by contrast, were more sensitive to input distribution. Semantic false memories depended on it entirely: whenever schematic structure was present in the input sequence, trained models showed the effect, irrespective of architecture (Fig 3B).

**Fig 3.**
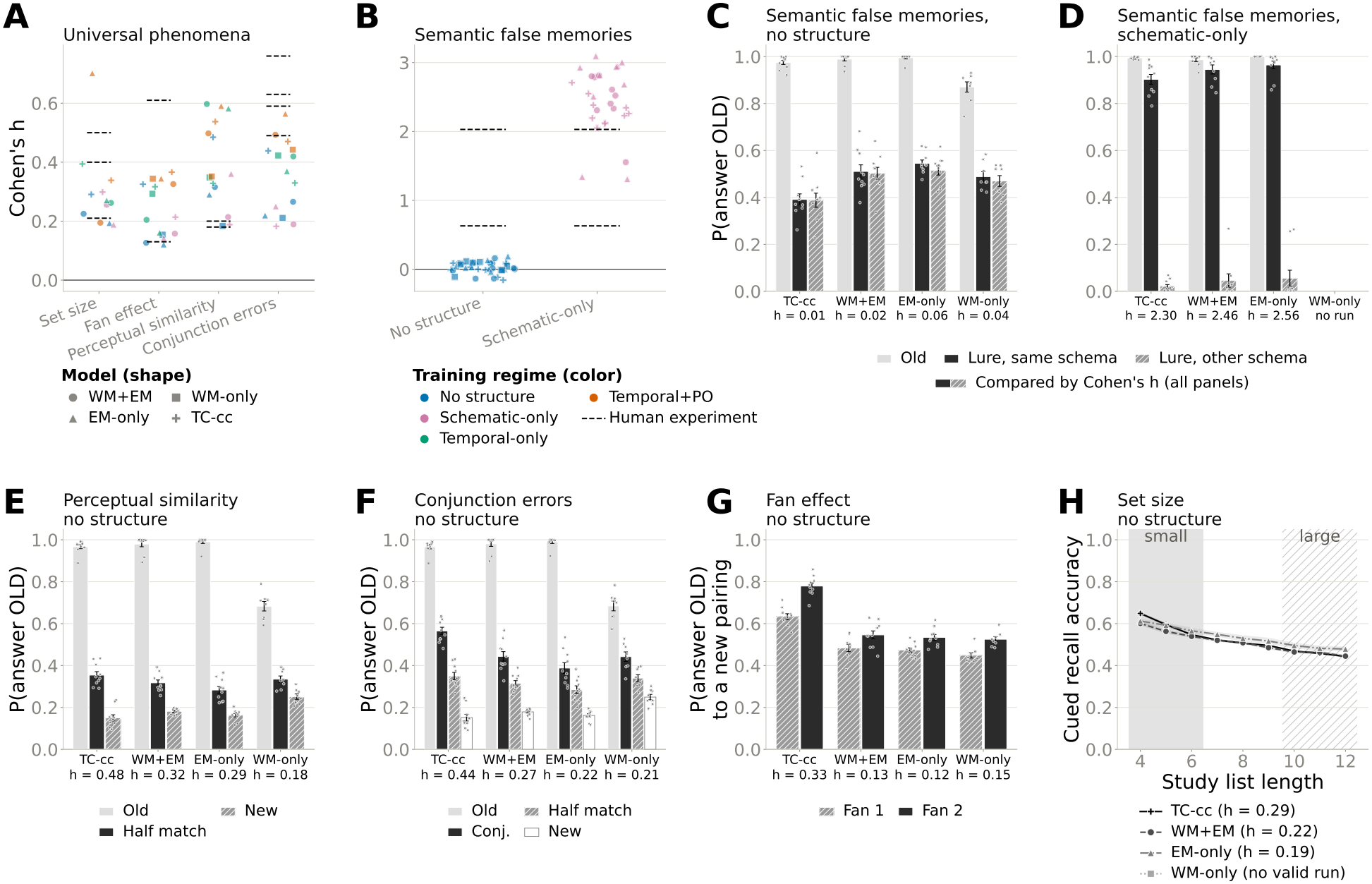
Presence of universal and input driven phenomena in trained models. **A**. Effect size of four phenomena: set size, fan effect, perceptual similarity, and conjunction errors, for all model architectures and training regimes (trained on all tasks; results for single-task training are shown in Fig S2, Fig S17 and Fig S18). Dots show the average effect size over repetitions (see Training and testing detailed). Values from human experiments are shown for qualitative comparison (see Table 7 and Table 8). **B**. Semantic false memory effect for all model architectures, in training regimes with and without schematic structure. Each dot represents a single model repetition. **C**,**D**. Detailed semantic false memory effect, for models trained without and with schematic structure, respectively. **E**. Perceptual similarity: probability of answering OLD to old, half-matching and new cues. **F**. Conjunction errors: probability of answering OLD to old, conjunction, half-matching and new cues. **G**. Fan effect: probability of answering OLD to a new pair containing an item associated with one (fan 1) or two (fan 2) other items in the study sequence. **H**. Set size: cued recall accuracy as a function of the study list length. For E-H, models were trained with no input structure. Dark and hatched areas indicate values compared by Cohen’s *h* to measure the effect size. For D and H, the WM-only model never reached within 0.1 of the target accuracy. Detailed plots of all phenomena, models and regimes can be found in Fig S12 and Fig S13.

#### Architecture and training jointly determine which phenomena appear

A model’s architecture can be tuned so that phenomena of interest are hardcoded into it, guaranteeing their appearance under any training regime. The TC-cc model illustrates this case: because most of its mechanisms are fixed and only a few components are learned, it exhibited all phenomena in all scenarios (Fig 4A). Conversely, an architecture can be built such that certain phenomena are structurally excluded, whatever training is used. The EM-only model is an example of this: it processes and integrates inputs into episodic memory independently of one another (no working memory), so that temporal effects such as contiguity, primacy, and recency cannot arise (Fig 4B). Between these two extremes, an architecture can instead be compatible with all phenomena while remaining flexible enough that none is enforced, leaving their emergence dependent on the fitting procedure. The WM+EM model illustrates this case: by default, when trained on sequences of independent inputs (no input structure), only universal phenomena appeared; but when exposed to partially observable and temporally structured sequences, the trained model’s behavior changed and additional phenomena emerged: contiguity, primacy, recency, and repetition (Fig 4C, 2).

**Fig 4.**
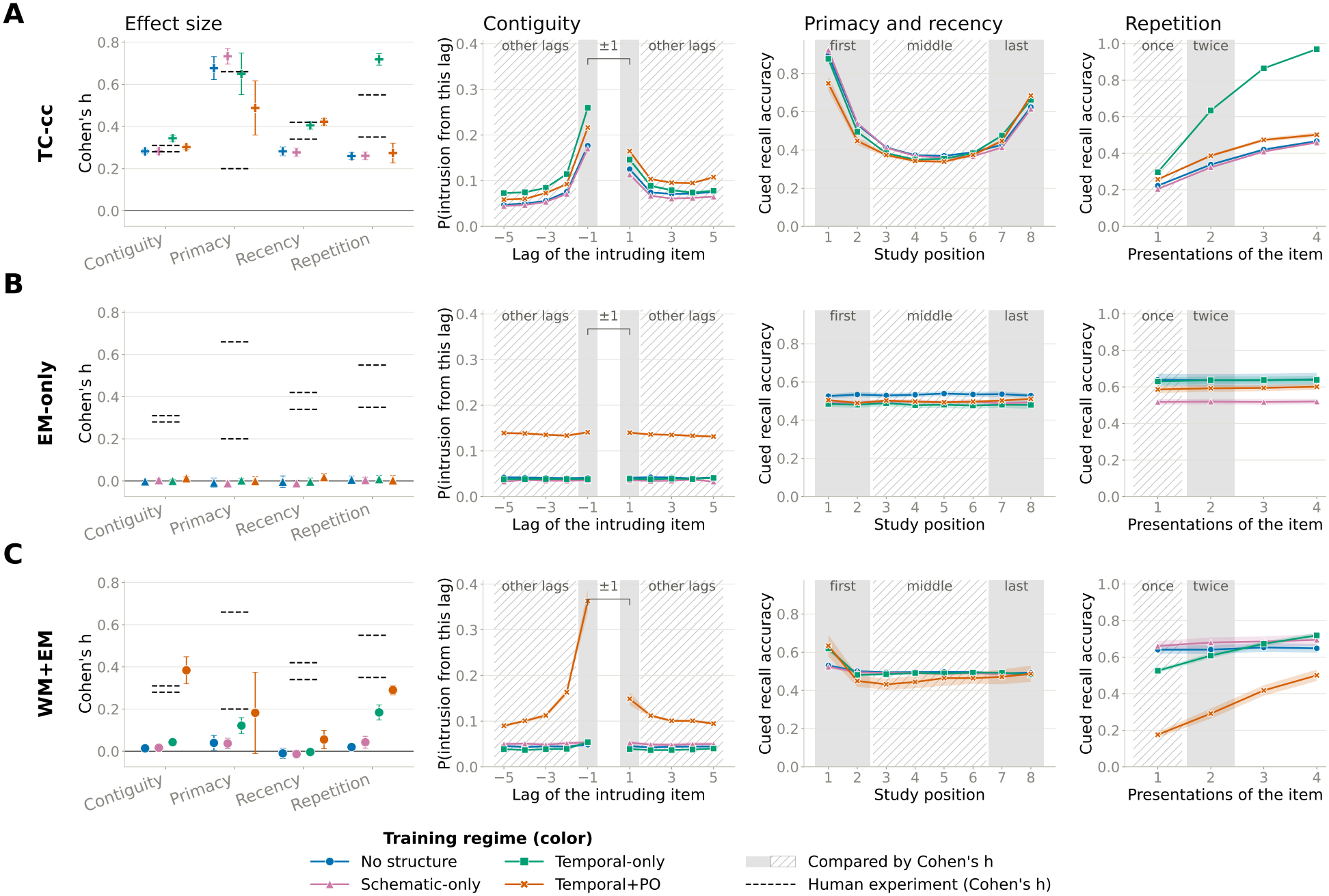
Presence of contiguity, primacy, recency, repetition effects in trained models. *First column:* effect size of phenomena for all model architectures and training regimes (trained on all tasks; results for single-task training are shown in Fig S2). Same procedure as in Fig 3. Dots show the mean ± SEM over repetitions. *Column 2, contiguity:* among recall errors, probability that the answer is an item studied at a given lag from the cued item. *Column 3, primacy and recency:* cued recall accuracy as a function of the study position. *Column 4, repetition:* cued recall accuracy for items as a function of the number of presentations. **A**. TC-cc model. **B**. EM-only model. **C**. WM+EM model. Colors represent training regimes, shaded and hatched areas indicate values compared by Cohen’s *h* to measure the effect size. The WM-only model never reached within 0.1 of the target accuracy for cued recall, and is thus excluded from this analysis.

#### Results are stable across training

Focusing on the WM+EM model, we found that effect sizes vary smoothly over training and that most phenomena remained present even once accuracy was close to 1 (Fig 5). The choice of training epoch to evaluate phenomena is therefore not critical: any epoch within a reasonable range around the target accuracy (see Training and testing detailed) would yield comparable results.

**Fig 5.**
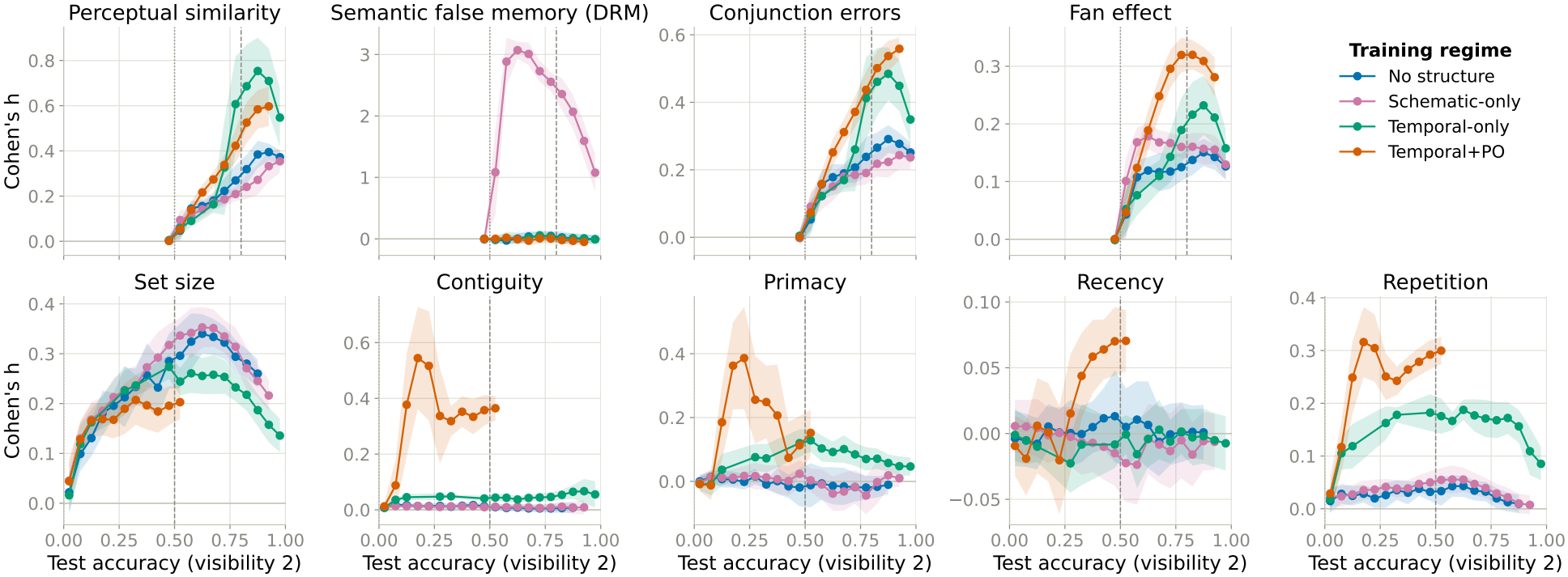
Effect sizes across training. Effect size of each phenomenon at different points during training of the WM+EM model, binned by the accuracy on the corresponding evaluation task (no input structure, 2 unmasked items per step). Dashed vertical lines show the target accuracy used to select epochs in main analyses (see Training and testing detailed). Results were averaged over 30 random seeds, and shaded areas indicate standard deviation.

#### Perceptual similarity effects are omnipresent

In humans, the probability of falsely recognizing an observation increases when perceptually similar observations have been studied. In our models, this effect appeared in every scenario we considered (Fig 3). More precisely, the probability of answering OLD to a new recognition cue increased monotonically with the fraction of matching content between the cue and previously studied views (Fig 6A). The same structure appeared at the representational level: embedding similarity increased with matching content even in untrained, randomly initialized models (Fig 6B).

**Fig 6.**
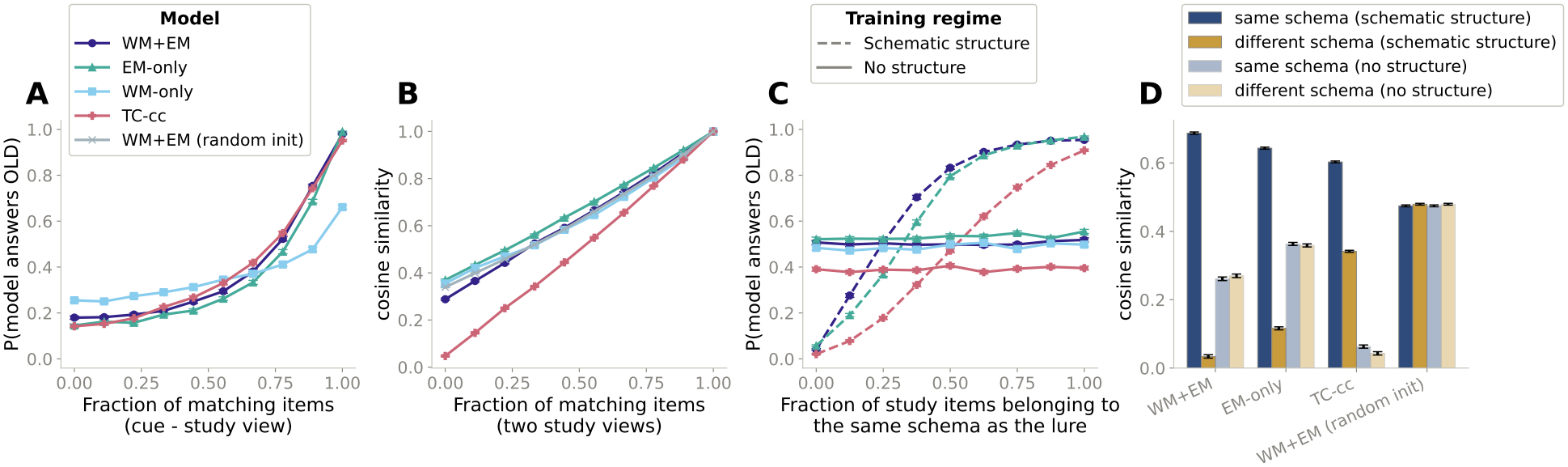
Perceptual and semantic similarity effects. A-B. Perceptual similarity effect. Models were trained on all tasks in an environment with no input structure. **A**. Probability that the model outputs OLD as a function of the fraction of matching items between the cue and a target study view. We used study sequences of length 8, where each study input had all 9 item positions unmasked, followed by a recognition cue that matched a target study view on some fraction of the positions and shared no content with the other study views. At a fraction of 1, and only there, was OLD the correct answer. **B**. Cosine similarity between the embeddings of two study views as a function of the fraction of matching items. We considered two fully unmasked study views that match on some fraction of the positions. **C-D. Semantic similarity effect**. Models were trained on all tasks, in environments with or without schematic structure. **C**. Probability that the model answers OLD as a function of the fraction of study items belonging to the same schema as the cued item. We used study sequences of length 8, where only one item is visible at each step, followed by a recognition cue. All items were distinct, and OLD was never the correct answer. A typical DRM experiment [5] would consider scenarios with 100% of items matching the cued item’s schema (critical lure) or 0% (unrelated lure). **D**. Similarity between the embeddings of two study views each containing a single unmasked item, in the case where their items belong to the same schema or different schemas.

#### No need for an explicit mechanism

Classical models explain similarity effects via explicit feature similarity computation between a cue and memory traces (e.g. MINERVA2 [71], GCM [72]). In our simulations, a variant with no key-value memory at all (WM-only in Fig 6A), and thus no explicit similarity computation, still showed the effect. This suggests that no dedicated similarity mechanism is required: the embedding similarity already present at initialization (Fig 6B), combined with a smooth readout of the memory state, which neural networks are biased toward learning [73], may suffice to produce it.

### Semantic false memories are due to input structure only

False memories created from semantically similar items have been widely studied in the human memory literature [5, 6, 74–77]. We modeled these semantic relationships by grouping items into schemas and modifying their co-occurrence probabilities (see Input format). We found that, even though schema information only impacted the input distribution and was never targeted by any training task, as soon as models were trained on sequences with schematic structure, they showed such false memory effects (Fig 3B).

Specifically, the probability of false recognition increased monotonically with the fraction of schema-consistent items in the study sequence (Fig 6C). The presence of this phenomenon depended on neither model architecture, nor training task (Fig S2). Its magnitude, however, varied between different models and tasks and over the course of optimization (Fig 5). We also observed that learned embeddings of schema-consistent items were more similar than embeddings of schema-inconsistent items (Fig 6D). These results suggest that models grouped items from the same schema into similar embeddings, which plausibly supported their recognition decisions. This is consistent with models in which memory distortions reflect learned environmental statistics [38, 39].

### Contiguity depends on architecture, training task, and input distribution

In humans, recall of one memory tends to trigger recall of temporally nearby memories, producing particular patterns of intrusions and errors [16–18], where the probability of an intrusion from an observation decreases with its temporal distance to the cued item. This contiguity effect is classically explained by Temporal Context Models (TCM) [22, 23], in which a slowly drifting context vector is associated with each observation, so that temporally close items come to share similar context. In our setup, the TC-cc model, with a similarly enforced mechanism, showed contiguity in every scenario we considered (Fig 4A). Tuning the model architecture can even isolate forward-only or backward-only contiguity, as shown by the TC-cx and TC-xc models (Fig 7A). On the other hand, flexible models can, in principle, learn to ignore information about neighboring views entirely to solve recognition and cued recall. This appears to be what the WM+EM model did in the ‘no structure’ input regime, with no contiguity effect appearing (Fig 4C). However, we found that this model can be incentivized to retrieve and use neighboring memories, by tuning the training task distribution (Fig 7C) or the input structure (Fig 7B). In both cases, contiguity emerged from training, particularly when neighboring information was useful for solving the training task. Under partial observability, for instance, information from neighboring time steps can be used to reconstruct the missing parts of an observation. This shows that contiguity does not need to be hardcoded into a memory system; it can emerge from the structure of the environment a model is trained in, and from the tasks it is optimized for.

**Fig 7.**
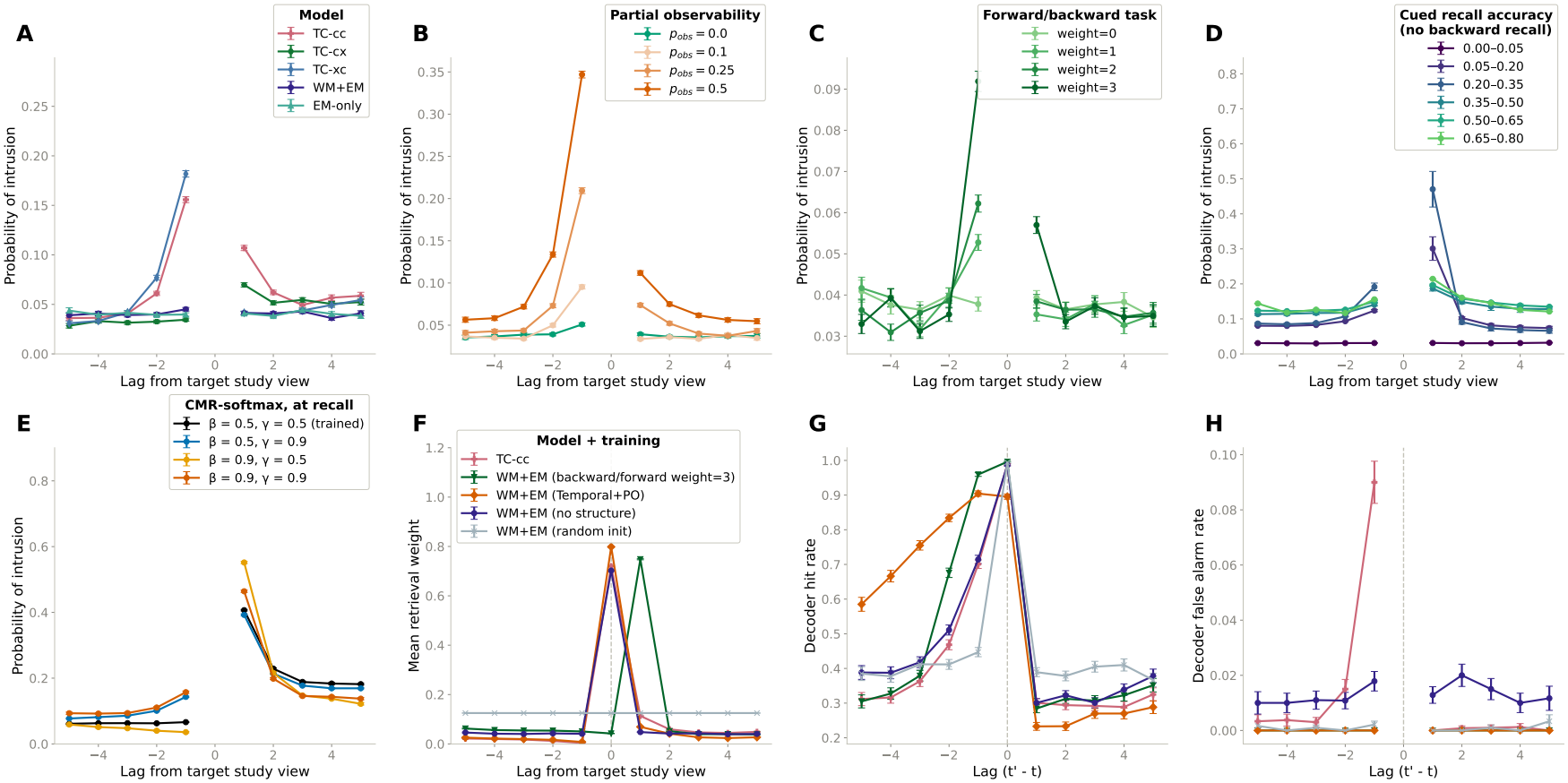
Contiguity effect in cued recall. A-E. Probability of an intrusion from study view at *t* + lag when the target view is at *t*. For testing, we used study sequences of length 8, where two items were visible at each step, and with *no input structure*. All study items were distinct. **A. Effect of model architecture**. Results for different model architectures trained on all tasks, with no input structure. **B. Effect of temporal structure and partial observability during training**. Results for the WM+EM model trained with temporal structure and on all tasks, while varying the amount of partial observability during training, from 0 (all study items observable) to 0.5 (half of the study items are unobserved and need to be reconstructed from neighboring views). **C. Effect of training tasks**. Results for the WM+EM model trained with temporal structure on all tasks, under different task weightings. By default, during training, recall cues were drawn at random from one of the four tasks (recognition, cued recall, forward recall, backward recall), each with a sampling weight of 1. Here, we varied the sampling weights of the forward and backward tasks from 0 (never sampled) to 3 (three times more likely to be sampled than recognition or cued-recall cues). **D. Forward bias from training**. Results for the WM+EM model trained with temporal structure and a partial observability of 0.5, as in B, but only on recognition, cued recall and forward recall (no backward recall). Each curve corresponds to a different stage of training, grouped by the model’s cued recall accuracy. **E. CMR-softmax model**. Results for the CMR-softmax model (see Temporal context variants) trained on all tasks with no input structure. At test time, we changed two parameters of the context update at recall steps: the drift rate *β* (how fast the context moves toward the current input) and the weight *γ* of the context retrieved from the cued item. **F. Forward mechanism: query-key retrieval**. We plot retrieval weights for stored memories (after applying softmax to query-key similarities) at recall time as a function of the lag to the target study view. **G. Backward mechanism: decoding all items from a single value**. We used study sequences with only one unmasked position. We trained an MLP decoder to identify, from a value *v*_*t*_ stored at time *t*, the presence of all items appearing in the study sequence (see Contiguity decoding experiments). We plot the decoder’s hit rate for an item appearing at time *t*^*′*^ as a function of the lag *t*^*′*^ − *t*. Positive lags correspond to future items, which in principle cannot be decoded from the current value. **H. Backward mechanism: decoding the current item from the value**. Same procedure as in G, but the decoder was trained to identify the single item observed at time *t* from the stored value *v*_*t*_. The decoder achieved near-perfect accuracy for all models, except for the TC-cc model, which produced a few false alarms at small negative lags.

#### Forward and backward biases

In most of our experiments, contiguity was biased backward: intrusions came more often from the view preceding the target than from the one following it (Fig 7A, 7B, 7C).

Humans typically show the opposite, a forward bias [78, 79]. We found that a forward bias can be induced by the architecture: TC-cx (Fig 7A) and the CMR-softmax model (Fig 7E) both showed one. A forward bias can also come from training: the WM+EM model trained with temporal structure and partial observability, on all tasks except backward recall, showed a clear forward bias (Fig 7D). This suggests that the forward bias in humans could reflect the greater usefulness of recalling what comes next (forward recall task), which might help anticipate upcoming events and adapt accordingly.

#### Distinct forward and backward mechanisms

Unlike TCM, in which both directions of contiguity arise from a single retrieval mechanism, our models relied on two distinct ones: the forward bias arose at retrieval, when querying the episodic memory store, while the backward bias arose at decoding, when interpreting retrieved memories. This is due to the fact that both keys and values are built causally: whatever memory is stored at time *t*^*′*^ can only depend on items observed up to *t*^*′*^, never on items observed later. **Forward mechanism:** at retrieval, the model observes a cue corresponding to a target study view *x*_*t*_, and generates a query designed to find memories containing *x*_*t*_ (cued recall). Except for the target key *k*_*t*_ itself, only a key stored after *t* can contain information about *x*_*t*_, through the working memory, and so can resemble the query. Retrieval is therefore biased towards memories stored *after* the target: a forward contiguity bias (Fig 7F). **Backward mechanism:** at decoding, once memories are retrieved from the episodic memory, their values are read out (see Models detailed). By the same logic, a retrieved value can only contain information about items from *before* it was stored, leading to a potential backward contiguity bias (Fig 7G). The backward contiguity bias can also depend on how easily different memories can be dissociated within a retrieved value: in the TC-cc model, information about *x*_*t*_ is harder to recover from *v*_*t*_ (Fig 7H), which may increase the backward contiguity effect.

Our models thus suggest a mechanism for contiguity that differs from that of TCM. Whether the human brain uses analogous mechanisms remains open; testing this would require dissociating memory retrieval from decoding, which we leave for future work.

## Discussion

### Summary of experiments and findings

We introduced a framework to train memory models and test for the presence of various memory phenomena. As the architecture, training tasks, and input distribution can be manipulated independently, we asked under which conditions each phenomenon emerges. We found that perceptual similarity, conjunction errors, the set size and fan effects appeared in every condition we tested. Semantic false memories depended only on the input distribution, emerging in all architectures whenever schematic structure was present during training. Contiguity, primacy, recency, and repetition depended on multiple factors: they could be built into the architecture (TC-cc) or excluded by it (EM-only), and in the flexible WM+EM model they emerged when trained with temporally structured, partially observable inputs. Most phenomena persisted even at near-perfect accuracy.

### Some phenomena are weak diagnostics of memory mechanisms

Memory phenomena are often used to compare models. Our results suggest that some phenomena carry little information for this purpose. Perceptual similarity, conjunction errors, the set size effect, and the fan effect appeared in every architecture we tested, and semantic false memories appeared in every architecture whenever the inputs had schematic structure. Within our model space, reproducing these effects therefore does not distinguish between mechanisms. By contrast, contiguity, primacy, recency, and repetition depended on the architecture and on the input distribution, which makes them more informative for comparing models of memory.

### Understanding the brain through its environment

The idea that behavior can be understood from the environment in which the brain operates has a long history in cognitive science, from rational analysis to ecological and bounded rationality [36, 80–83]. Our framework allows us to explore this idea, by varying environmental and architectural constraints independently, and our results provide two concrete examples.

First, semantic false memories arose only from items that tend to co-occur in the input (Fig 6C). No particular architecture was necessary. This simplified structure can stand for many regularities of natural environments, such as words that co-occur in text and speech, or objects that appear together in scenes, like trees and leaves or fish and water. Our results show that this minimal form of schematic structure is sufficient for false memories to emerge. We hypothesize that the same principle holds for richer schematic structures, with the structure of the input, rather than a specific architecture, responsible for memory distortions. Previous models explained schema-based distortions with generative architectures, such as variational autoencoders [38, 39] or vector-quantized autoencoders [84]. Our results suggest that specific architectures may not be necessary. We hypothesize that any model that learns to solve memory tasks will adapt to the statistics of its inputs, and will therefore show these effects whenever the inputs contain schematic structure.

Second, contiguity arose when neighboring memories were useful for reconstructing missing information during training. Partial observability is omnipresent in natural environments, where a complete picture of a scene or event must often be assembled across several moments. Aggregating temporally neighboring memories may therefore be useful in the natural world, and produce characteristic errors when tested in laboratory tasks with independent items. Both phenomena may thus reflect strategies adapted to the training environment, rather than failures of the memory system.

### Training procedure as a modeling hypothesis

Task-trained modeling is becoming an increasingly common approach to studying human memory [40–43]. A natural choice is to train models on the tasks used in laboratory experiments, such as free recall of lists of independent words [41, 42]. Our results show that this choice is not neutral: the same WM+EM architecture showed different phenomena depending on its training inputs (Fig 4C, Fig 7). We therefore suggest treating the choice of training tasks and inputs as a major part of the modeling effort, with each motivated and varied like any other modeling hypothesis.

### Different models for different purposes

Classical and task-trained models answer different questions. Classical models, with few parameters and explicit mechanisms, isolate a minimal mechanism sufficient to produce a phenomenon and allow precise fits to data. Task-trained models make fewer assumptions about mechanism: they can be applied to many tasks and inputs at once, and reveal under which conditions phenomena emerge. Because our framework expresses classical and machine-learning architectures in a common model space, it makes it possible to move between these two approaches, constraining a flexible model or relaxing a constrained one to identify which constraints, if any, each phenomenon requires.

### Scope and design choices

Our setting is deliberately abstract and small in scale, both in sequence length and in the number of items to be stored. This is enough to study the phenomena of interest, and keeps training interpretable and cheap enough to vary architectures, tasks, and input distributions independently. Naturalistic stimuli would bring the models closer to everyday memory [85], but their statistics cannot easily be controlled, and separating the effects of schematic structure, temporal structure and partial observability would be difficult. Each task consists of a single cue answered by a single memory access, so that every trial has a single correct answer, in order to focus on the core memory processes for storage and retrieval. This excludes paradigms such as free recall, which adds a retrieval policy on top of this memory core that recent task-trained models have begun to study [41, 42]. Finally, we compared models with human behavior qualitatively. The nine phenomena were measured in different experiments, with different stimuli and procedures, which our abstract inputs cannot reproduce exactly. Effect sizes depend on these details, in humans as in our models, and vary across studies. The presence of each effect, by contrast, is largely consistent (Tables 7 and 8). We therefore tested qualitatively whether each effect is present, which is what our questions require: can a single model show all phenomena, and under which conditions do they emerge?

### Conclusion

Task-trained models complement classical cognitive models by asking under which conditions memory phenomena arise. The architecture, the training tasks, and the input distribution can each be tuned, which allows us to make explicit hypotheses and test them. As these models are trained in richer environments and compared more closely to humans, they may help explain not only what human memory does, but why it behaves the way it does.

## Methods

### Input format detailed

#### Input format

At each timestep *t*, the model receives an observation 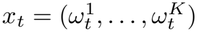 a set of *K* co-occurring items drawn from a finite vocabulary Ω (Fig 1C). A sequence consists of *T* successive observations *x*_1_, …, *x*_*T*_. The rest of this section shows how this format lets us add different types of structures and regularities, and simulate different kinds of experiments.

#### Schematic structure

The item vocabulary Ω is partitioned into *n*_schemas_ disjoint schemas. A schema is sampled once per sequence, and each item is drawn from that schema with probability *p*_schema_ and uniformly from the rest of the vocabulary otherwise. Larger *p*_schema_ increases the tendency of co-occurring items to belong to the same schema.

#### Temporal structure

For each of the *K* positions independently, the item at timestep *t* is copied from timestep *t* −1 with probability *p*_temporal_, and resampled otherwise. Larger *p*_temporal_ increases similarity between neighboring observations.

#### Partial observability

Independently of the structure above, each individual item 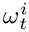 is replaced by a mask token with probability *p*_obs_. Importantly, these items are unobserved but can still be targeted by recall cues (see Tasks detailed). This exposes the model to sequences in which any given item may be temporarily unavailable, and must be reconstructed from neighboring timesteps by exploiting the temporal structure.

#### Masking (field of view)

Finally, a subset of the *K* positions is masked for the *entire* sequence. At training time each position is independently masked with probability *p*_masked_; at test time, the masked positions are chosen to match the target paradigm: masking all but one position simulates a list of single items, masking all but two simulates paired associates, and leaving more positions unmasked models richer inputs such as images or scenes.

#### Regimes considered

In our simulations, we considered five main input structure regimes, which are defined in Table 2.

**Table 2.** Study sequence parameters for the different input regimes.

| **Regime** | ***p***<sub>schema</sub> | ***p***<sub>temporal</sub> | ***p***<sub>obs</sub> | ***p***<sub>masked</sub> |
|---|---|---|---|---|
| No structure | 1/*n*<sub>schemas</sub> | 0 | 0 | 0.5 |
| Schematic-only | 0.75 | 0 | 0 | 0.5 |
| Temporal-only | 1/*n*<sub>schemas</sub> | 0.75 | 0 | 0.5 |
| Temporal + partial observability | 1/*n*<sub>schemas</sub> | 0.75 | 0.5 | 0.5 |
| Schematic + temporal + partial observability | 0.75 | 0.75 | 0.5 | 0.5 |

**Table 3.**
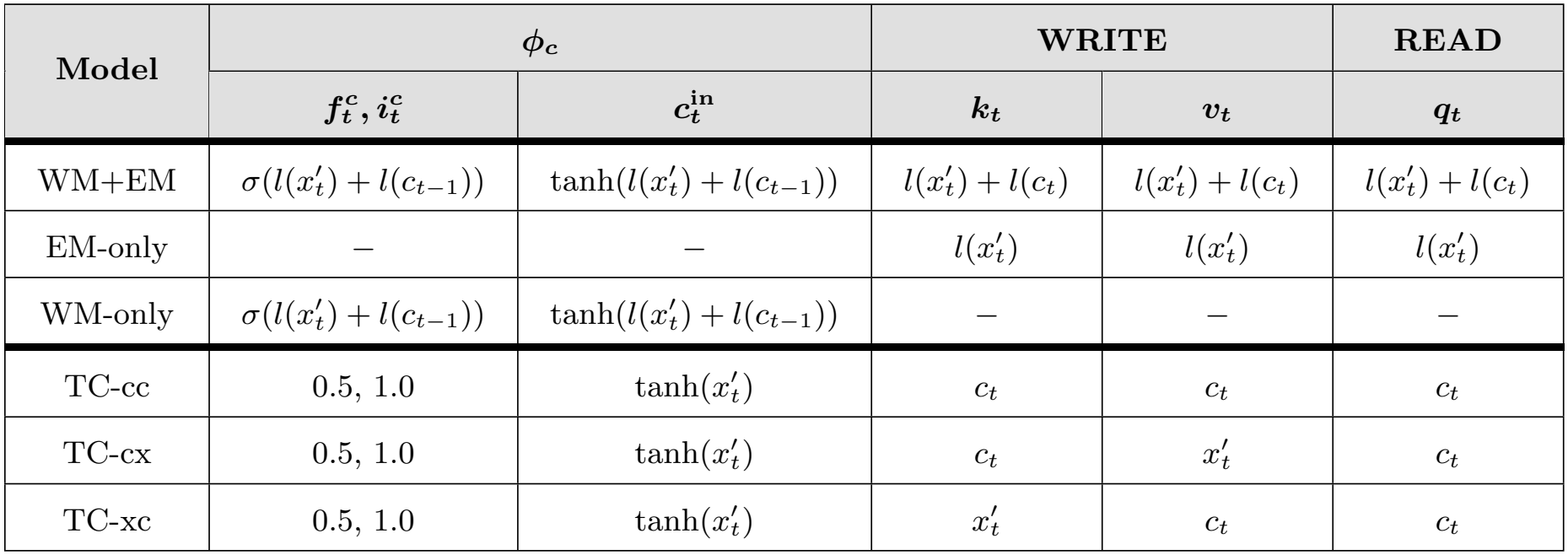
Models considered in this work, with the components that define their state update, write, and read operations. For all models, the READ operation is performed as 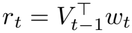 with *w*_*t*_ = softmax(*K*_*t−*1_*q*_*t*_), and the output is 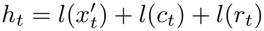, where the notation *l*(*x*) indicates a learned linear map with its own parameters, e.g. 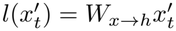 Absent components are indicated by “−”. We also considered other activation functions than tanh in Fig S9.

| **Model** | ***ϕ<sub>c</sub>*** |  | **WRITE** |  | **READ** |
|  | ***f<sub>t</sub><sup>c</sup>, i<sub>t</sub><sup>c</sup>*** | ***c<sub>t</sub>***<sup>**in**</sup> | ***k<sub>t</sub>*** | ***v<sub>t</sub>*** | ***q<sub>t</sub>*** |
|---|---|---|---|---|---|
| WM+EM | *σ*(*l*(*x*′<sub>*t*</sub>) + *l*(*c*<sub>*t*−1</sub>)) | tanh(*l*(*x*′<sub>*t*</sub>) + *l*(*c*<sub>*t*−1</sub>)) | *l*(*x*′<sub>*t*</sub>) + *l*(*c*<sub>*t*</sub>) | *l*(*x*′<sub>*t*</sub>) + *l*(*c*<sub>*t*</sub>) | *l*(*x*′<sub>*t*</sub>) + *l*(*c*<sub>*t*</sub>) |
| EM-only | − | − | *l*(*x*′<sub>*t*</sub>) | *l*(*x*′<sub>*t*</sub>) | *l*(*x*′<sub>*t*</sub>) |
| WM-only | *σ*(*l*(*x*′<sub>*t*</sub>) + *l*(*c*<sub>*t*−1</sub>)) | tanh(*l*(*x*′<sub>*t*</sub>) + *l*(*c*<sub>*t*−1</sub>)) | − | − | − |
| TC-cc | 0.5, 1.0 | tanh(*x*′<sub>*t*</sub>) | *c*<sub>*t*</sub> | *c*<sub>*t*</sub> | *c*<sub>*t*</sub> |
| TC-cx | 0.5, 1.0 | tanh(*x*′<sub>*t*</sub>) | *c*<sub>*t*</sub> | *x*′<sub>*t*</sub> | *c*<sub>*t*</sub> |
| TC-xc | 0.5, 1.0 | tanh(*x*′<sub>*t*</sub>) | *x*′<sub>*t*</sub> | *c*<sub>*t*</sub> | *c*<sub>*t*</sub> |

#### Implementation details

In our simulations, we used a vocabulary size of |Ω| = 64 and *n*_schemas_ = 4 (variations can be found in Fig S8 and Fig S10). Each input *x*_*t*_ contains up to *K* = 9 co-occurring items. In addition to the study sequence and recall cue, input sequences contain two special inputs: a start input *x*_0_ filled with the special token *ω*_start_ and a separator input *x*_*T* +1_ filled with the special token *ω*_separator_. During training, the sequence length *T* varied between 2 and 16.

### Models detailed

At each timestep, the model’s components are updated as follows, where 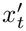 is an input embedding, 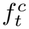 is a forget gate, 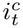 is an input gate, and 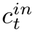 is a candidate working memory:

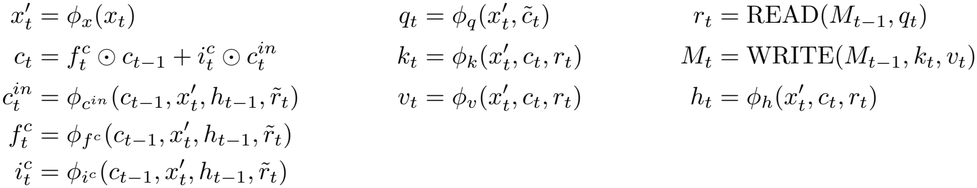

where

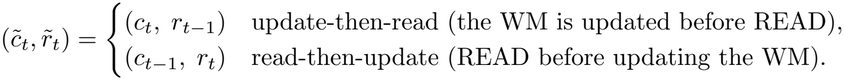

Input and forget gates can be scalars between 0 and 1, or vectors applied element-wise. The functions 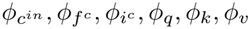 may be fixed or learned, use any subset of their listed inputs, and vary between models (Table 3, Table S1). In our experiments, the input embedding and the memory output are the same for all models:

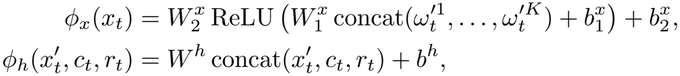

where all 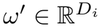 are learned embeddings of items from the vocabulary 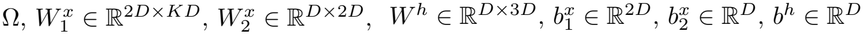. Models used a hidden dimension of *D* = 64, with item embedding dimension of *D*_*i*_ = 16. An alternative embedding was also considered in Fig S16, producing similar results. The READ and WRITE operations are described below.

#### WRITE operation

The WRITE operation is the means by which an association between a key *k*_*t*_ and a value *v*_*t*_ is stored in the episodic memory *M*_*t*_. Typically, the write operation can be expressed as simply appending *k*_*t*_ to a matrix of keys *K*, and *v*_*t*_ to a matrix of values *V* :

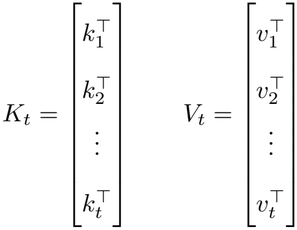

Depending on the READ operation used, storing these growing matrices explicitly is not necessary and a more biologically plausible memory representation for *M*_*t*_ can be used instead, e.g. *M*_*t*_ ∈ ℝ^*D×D*^ accumulates outer products of keys and values in [22, 23, 56, 67], a form of memory also known as fast weights [68].

#### READ operation

The READ operation is the means by which the model can access previously stored information in *M*_*t*_ using a query *q*_*t*_. Typically, the READ operation computes the similarity between *q*_*t*_ and previously stored keys in *K*_*t−*1_, then retrieves a weighted sum of stored values based on these similarities, i.e. 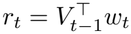 with *w*_*t,i*_ = *θ*(*q*_*t*_, *k*_*i*_) (or normalized as 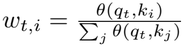 where *θ* is a function to compute the similarity between a query and a stored key. Different choices of similarity and normalization functions recover classical and modern associative memory models [86], with the softmax-normalized dot product corresponding to modern Hopfield networks and Transformer attention [51, 87].

Overall, this formulation was made to express as many models from the literature as possible and to make explicit the choices one has to make when designing a model. This allowed us to build Table S1 for a direct comparison of the components of each model. The models used in our experiments are described in Table 3.

### Temporal context variants

For comparison to our custom models, we implemented a version of the Context Maintenance and Retrieval model (CMR) [23] that receives the same inputs and produces its answers with the same readout as our other models. We considered two variants that differ in how items are retrieved from context: a *linear* readout (CMR-linear), like all memory accesses in the original CMR, and a *softmax* readout (CMR-softmax), which plays a role analogous to non-linear rules used for the recall process (Eq. 13 in [22], or Eq. 10 in [23]).

#### Original formulation

We describe the model with our notation, where *x*_*t*_ is the input at step *t* and *c*_*t*_ the temporal context. The context is a unit-norm vector that drifts with each input. The current input first retrieves a context through an input-to-context matrix *M* ^*xc*^,

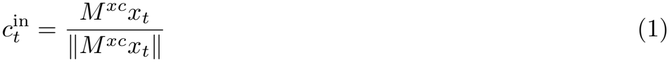

and the context moves towards this input,

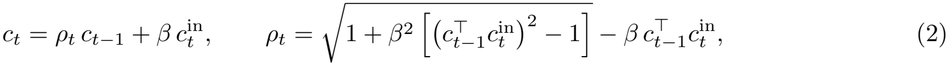

where *β* is a free parameter and *ρ*_*t*_ is chosen so that *c*_*t*_ keeps a unit norm. Associations are learned as Hebbian outer products. In a simple form close to CMR, the input-to-context matrix combines pre-experimental associations (identity here), with the associations formed during the study list, weighted by some parameter *γ*,

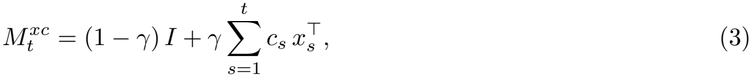

and a context-to-input matrix stores the reverse associations,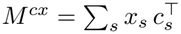. At recall, the current context activates the studied inputs, *a*_*t*_ = *M* ^*cx*^*c*_*t*_, and this activation is passed to a non-linear function to compute item recall probabilities.

#### Formulation in our framework

Since both matrices are sums of outer products, reading them is equivalent to reading a set of key-value pairs with linear weights: for any query *q*_*t*_, 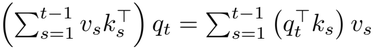. The model can therefore be written with the WRITE and READ operations of our framework, with the working memory component *c*_*t*_ playing the role of the temporal context.

#### WRITE operation

At each step *t*, the model writes two associations, input-to-context and context-to-input:

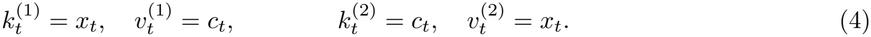

#### READ operation

At step *t*, the model reads the entries written at the previous steps, before writing a new one. The context retrieval uses the input as query, 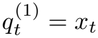, with linear weights,

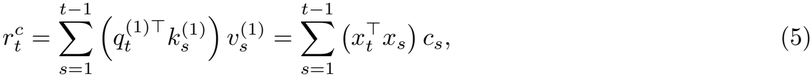

so that the input to the context of the original formulation is

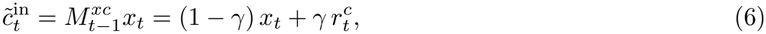

which is then normalized and used to update *c*_*t*_ as above. The input retrieval then uses the updated context as query, 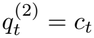,

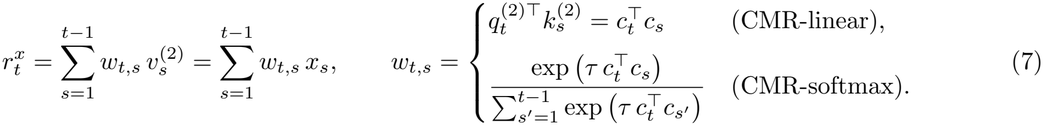

With linear weights, 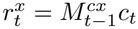 is the activation *a*_*t*_ of the original formulation. With softmax weights, 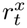 is dominated by the inputs whose associated context best matches the current one.

#### Implementation details

The input *x*_*t*_ is obtained with the same input embedding as in our other models, followed by a normalization to unit norm. The context is initialized to a learned vector *c*_0_, also normalized to unit norm. The output is produced by linearly combining the input, the context and the retrieved input, 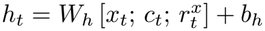, and *h*_*t*_ is passed to the same readout as in our other models. The drift rate *β*, the weight *γ* of the learned associations and the inverse temperature *τ* are fixed (Table 4); all other parameters (input embedding, *c*_0_, *W*_*h*_, *b*_*h*_ and readout) are learned, with the same training procedure as our other models.

**Table 4.** Parameters of the CMR variants.

| **Parameter** | **CMR-linear** | **CMR-softmax** |
|---|---|---|
| *β* | 0.5 | 0.5 |
| *γ* | 0.5 | 0.5 |
| Input retrieval | linear | softmax |
| *τ* | – | 10 |

### Tasks detailed

As described in Input format detailed, a model observes a sequence of study inputs *x*_1_, …, *x*_*T*_, where each 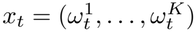 is a set of *K* co-occurring items, followed by a separator input *x*_*T* +1_ and a recall cue *x*_*T* +2_. The model produces an output state *h*_*T* +2_. Then, an MLP classifier takes *h*_*T* +2_ alongside a task indicator *u*_*T* +2_ = (*u*^task^, *u*^pos^) and outputs a probability distribution over Ω ∪ {OLD, NEW}. Here, *u*^task^∈ {0, 1, 2, 3} specifies which memory task to perform, and *u*^pos^∈ {1, …, *K*} indexes a particular position within the observation. The four memory tasks with corresponding targets are depicted in Fig 1D and summarized in Table 5.

**Table 5.** Summary of the four memory tasks.

| **Task** | ***u*<sup>task</sup>** | **Target *y*** | **Description** |
|---|---|---|---|
| Recognition | 0 | OLD / NEW | The cue *x*<sub>*T*+2</sub> is either a negative cue filled with random items (matching the masking pattern of the study sequence) or a positive cue corresponding to a random study view. In both cases, we apply additional random masking to the cue. The task is to distinguish positive from negative cues. |
| Cued recall | 1 | $\omega_{\tau}^{u^{\text{pos}}}$ | The cue *x*<sub>*T*+2</sub> corresponds to a random study view *x*<sub>*τ*</sub> (with any potential partial observability removed) with a random position *u*<sup>pos</sup> masked. The task is to reconstruct the item at position *u*<sup>pos</sup>. |
| Forward recall | 2 | $\omega_{\tau+1}^{u^{\text{pos}}}$ | The cue *x*<sub>*T*+2</sub> is equal to a random past observation *x*<sub>*τ*</sub> (avoiding last study observation), removing any potential partial observability, and *u*<sup>pos</sup> corresponds to a random unmasked position. The task is to predict the item at position *u*<sup>pos</sup> in the subsequent observation. |
| Backward recall | 3 | $\omega_{\tau-1}^{u^{\text{pos}}}$ | The cue *x*<sub>*T*+2</sub> is equal to a random past observation *x*<sub>*τ*</sub> (avoiding first study observation), removing any potential partial observability, and *u*<sup>pos</sup> corresponds to a random unmasked position. The task is to predict the item at position *u*<sup>pos</sup> in the preceding observation. |

The memory model’s output and the task indicator are integrated into a final MLP classifier as follows:

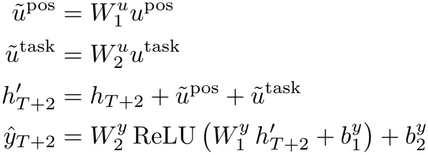

where *u*^pos^ is one-hot encoded (or all-zero when position is irrelevant for the task), *u*^task^ is one-hot encoded, 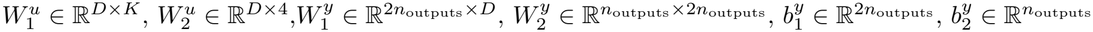 with *n*_outputs_ = |Ω| + 2 (vocabulary size and OLD/NEW). Alternative task and readout components were also considered in Fig S16, producing similar results.

### Training and testing detailed

We trained models with cross-entropy loss between the predicted distribution *ŷ* and the target label *y*, for 500 epochs each composed of 5000 sequences. After each epoch, we saved the state of the models and evaluated their performance on two target tasks: recognition and cued recall of pairs of items, with no input structure. For evaluating phenomena, unless stated otherwise, we selected the epoch where the model was closest to human accuracy on the target tasks. Human accuracy for the recognition task varies depending on experiments and modalities, with hit rate mostly falling in the range from 0.6 to 0.9, and false alarm rate mostly falling in the range from 0.1 to 0.4 (see Table 7). We chose a target accuracy of 0.8 for recognition of paired associates. Similarly, accuracy for the cued recall task varies between experiments, ranging from around 0.3 to 0.8 (see Table 8). We chose a target accuracy of 0.5 for cued recall of paired associates. We repeated the training and testing processes 10 times with different seeds. Models whose accuracy never came within 0.1 of the target were excluded from the main results.

#### Phenomena assessment

In the human memory literature, the phenomena in Table 1 are usually assessed qualitatively, from the shape of a curve (e.g., the U-shaped serial position curve for primacy and recency) or from a difference between two conditions (e.g., more false recognitions for related than for unrelated lures). We reproduced these plots for our models, which allows a direct visual comparison with experimental findings. Additionally, to allow concise comparisons across models and training settings, we summarized each phenomenon with a single effect size. We reduced each phenomenon to a comparison between two response probabilities: *p*_1_, measured in the condition for which the phenomenon predicts the higher value, and *p*_2_, measured in a control condition. The test setting and the definitions of *p*_1_ and *p*_2_ for every phenomenon are given in Table 6. We quantified the difference between the two probabilities with Cohen’s *h* [88]:

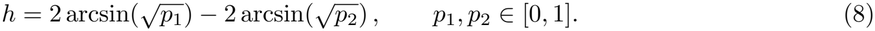

**Table 6.**
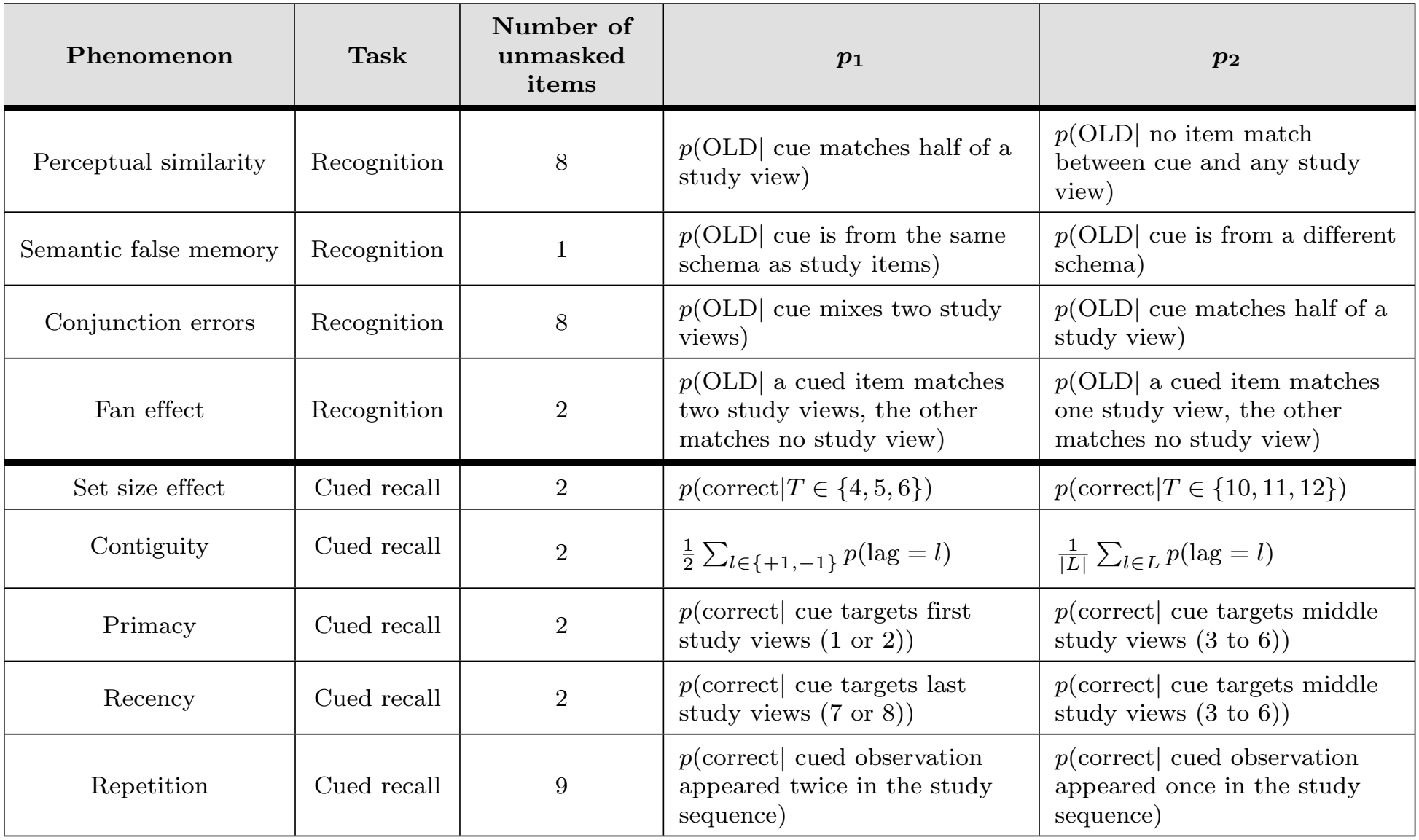
Settings used to evaluate the effect size (Cohen’s *h*) of all phenomena. The tests always compared two probabilities *p*_1_ and *p*_2_. In all cases, we used a sequence length of *T* = 8 (results for different sequence lengths can be found in Fig S14 and Fig S15), except for the set size effect where *T* was varied. In all cases, study views were independent (no input structure), except for semantic false memories where all study items were drawn from the same schema. For contiguity, *L* contains all possible lags except −1, 0, +1, and 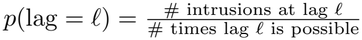.

| **Phenomenon** | **Task** | **Number of unmasked items** | ***p*<sub>1</sub>** | ***p*<sub>2</sub>** |
|---|---|---|---|---|
| Perceptual similarity | Recognition | 8 | *p*(OLD\| cue matches half of a study view) | *p*(OLD\| no item match between cue and any study view) |
| Semantic false memory | Recognition | 1 | *p*(OLD\| cue is from the same schema as study items) | *p*(OLD\| cue is from a different schema) |
| Conjunction errors | Recognition | 8 | *p*(OLD\| cue mixes two study views) | *p*(OLD\| cue matches half of a study view) |
| Fan effect | Recognition | 2 | *p*(OLD\| a cued item matches two study views, the other matches no study view) | *p*(OLD\| a cued item matches one study view, the other matches no study view) |
| Set size effect | Cued recall | 2 | *p*(correct\|*T* ∈ {4, 5, 6}) | *p*(correct\|*T* ∈ {10, 11, 12}) |
| Contiguity | Cued recall | 2 | $\frac{1}{2} \sum_{l \in \{+1,-1\}} p(\text{lag} = l)$ | $\frac{1}{\|L\|} \sum_{l \in L} p(\text{lag} = l)$ |
| Primacy | Cued recall | 2 | *p*(correct\| cue targets first study views (1 or 2)) | *p*(correct\| cue targets middle study views (3 to 6)) |
| Recency | Cued recall | 2 | *p*(correct\| cue targets last study views (7 or 8)) | *p*(correct\| cue targets middle study views (3 to 6)) |
| Repetition | Cued recall | 9 | *p*(correct\| cued observation appeared twice in the study sequence) | *p*(correct\| cued observation appeared once in the study sequence) |

**Table 7.** Exemplar papers on memory phenomena based on recognition. Papers were chosen based on similarity of tasks and inputs to our setting, and data availability. Effect sizes are computed as described in Training and testing detailed.

| **Phenomenon** | **Paper** | **Task+modality** | **Seq. length** | **Hit rate** | ***p*<sub>1</sub> (FA for lures)** | ***p*<sub>2</sub> (FA for foil)** | **Cohen's h** |
|---|---|---|---|---|---|---|---|
| Perceptual similarity | [4] | Recognition of images | 240 | 0.365 | 0.09 | 0.045 | 0.18 |
| Perceptual similarity | [3] | Recognition of images | 192 | 0.814 | 0.512 | 0.412 | 0.2 |
| Semantic false memories | [5] | Recognition of words | 72 | 0.86 | 0.84 | 0.02 | 2.03 |
| Semantic false memories | [6] | Recognition of words | 26 | 0.63 | 0.54 | 0.24 | 0.63 |
| Conjunction errors | [7] | Recognition of images | 6 | 0.87 | 0.46 | 0.23 | 0.49 |
| Conjunction errors | [9] | Recognition of faces | 5 | 0.86 | 0.535 | 0.181 | 0.76 |
| Conjunction errors | [9] | Recognition of abstract figures | 4 | 0.79 | 0.257 | 0.056 | 0.59 |
| Conjunction errors | [8] | Recognition of faces | 6 | 0.81 | 0.48 | 0.19 | 0.63 |
| Fan effect | [14] | Recognition of sentences | 64 | 0.73 | 0.31 | 0.08 | 0.61 |
| Fan effect | [15] | Recognition of word pairs | 200 | 0.45 | 0.055 | 0.03 | 0.13 |

**Table 8.** Exemplar papers on memory phenomena based on cued recall. Values marked with * were estimated from figures in the original papers. Papers were chosen based on similarity of tasks and inputs to our setting, and data availability. Effect sizes are computed as described in Training and testing detailed.

| **Phenomenon** | **Paper** | **Task+modality** | **Seq. length** | **Accuracy** | ***p*<sub>1</sub>** | ***p*<sub>2</sub>** | **Cohen's h** |
|---|---|---|---|---|---|---|---|
| Set size effect | [11] | Cued recall of word pairs | 2-32 | 0.82 | 0.86 | 0.78 | 0.21 |
| Set size effect | [10] | Cued recall of Hungarian word pairs | 2-8 | 0.6* | 0.72* | 0.48* | 0.5 |
| Set size effect | [12] | Cued recall of word pairs | 5-10 | 0.5* | 0.6* | 0.4* | 0.4 |
| Contiguity | [16] | Cued recall of word pairs | 12 | 0.60 | 0.17 | 0.07 | 0.31 |
| Contiguity | [17] | Cued recall of word pairs | 9 | 0.57* | 0.2* | 0.1* | 0.28 |
| Primacy | [19] | Cued recall of (digit, word) | 10 | 0.424 | 0.634 | 0.310 | 0.66 |
| Primacy | [20] | Cued recall of (position, word) | 7 | 0.5* | 0.53* | 0.43* | 0.2 |
| Recency | [19] | Cued recall of (digit, word) | 10 | 0.424 | 0.517 | 0.310 | 0.42 |
| Recency | [20] | Cued recall of (position, word) | 7 | 0.5* | 0.6* | 0.43* | 0.34 |
| Repetition | [13] | Cued recall of word pairs | 60 | 0.29 | 0.46 | 0.29 | 0.35 |
| Repetition | [12] | Cued recall of word pairs | 10 | 0.4* | 0.67* | 0.4* | 0.55 |

The sign of *h* indicates the direction of the effect: *h >* 0 when *p*_1_ *> p*_2_. For reference, we computed the same measure from the human studies listed in Table 7 and Table 8. Because protocols, stimulus modalities and list lengths differ substantially across studies and from our simulations, these values should be read as indicating the typical direction and order of magnitude of each effect, not as quantitative targets for the models.

#### Implementation details

To accelerate training and testing, we batched multiple recall cues: for a given study sequence of length *T*, we gave *T* different recall cues to the model in parallel. Each phenomenon was evaluated using 2000 test sequences. All models were trained with Adam (learning rate 10^*−*3^, *β* = (0.9, 0.999)) on a cross-entropy loss over target tokens, with gradients clipped to a global L2 norm of 1.0.

### Contiguity decoding experiments

In Fig 7, we performed some analyses with an MLP decoder. We describe them in more detail here. In Fig 7G, we presented the model with sequences of *T* = 8 study views, each containing a single item at a random, unmasked position (all other items masked), with all items drawn without replacement so no item repeats within a sequence. We recorded the model’s value vector *v*_*t*_, the representation it computes to write into memory at study step *t*, at every step *t* ∈ {1, …, *T*}. We used 1000 such sequences (80/20 train/test split), and trained a single multi-layer perceptron decoder (one hidden layer of 128 units, ReLU activation, linear output over all vocabulary items) to predict, from *v*_*t*_ alone, which items are present in the sequence (at any position). The decoder was trained with binary cross-entropy (one sigmoid output per item), with positive/negative class balancing. At test time, we used held-out sequences never used in training and asked, for a given lag *ℓ* = *t*^*′*^−*t*, whether the decoder’s output from *v*_*t*_ correctly flagged the item that was actually shown at study position *t*^*′*^ = *t* + *ℓ*.

Fig 7H uses identical probe sequences, decoder architecture, and training procedure, with one change: the decoder had to predict only the item present at the current step. Hence, results at any lag *ℓ* ≠ 0 are false alarms.

## Acknowledgments

We thank Marcelo Mattar and Wulfram Gerstner for useful discussions.

## Data availability

All the code used for running simulations and plotting is available at https://github.com/gruaz-lucas/modeling_human_memory.

https://github.com/gruaz-lucas/modeling_human_memory.

## Supplementary material

**Table S1.**
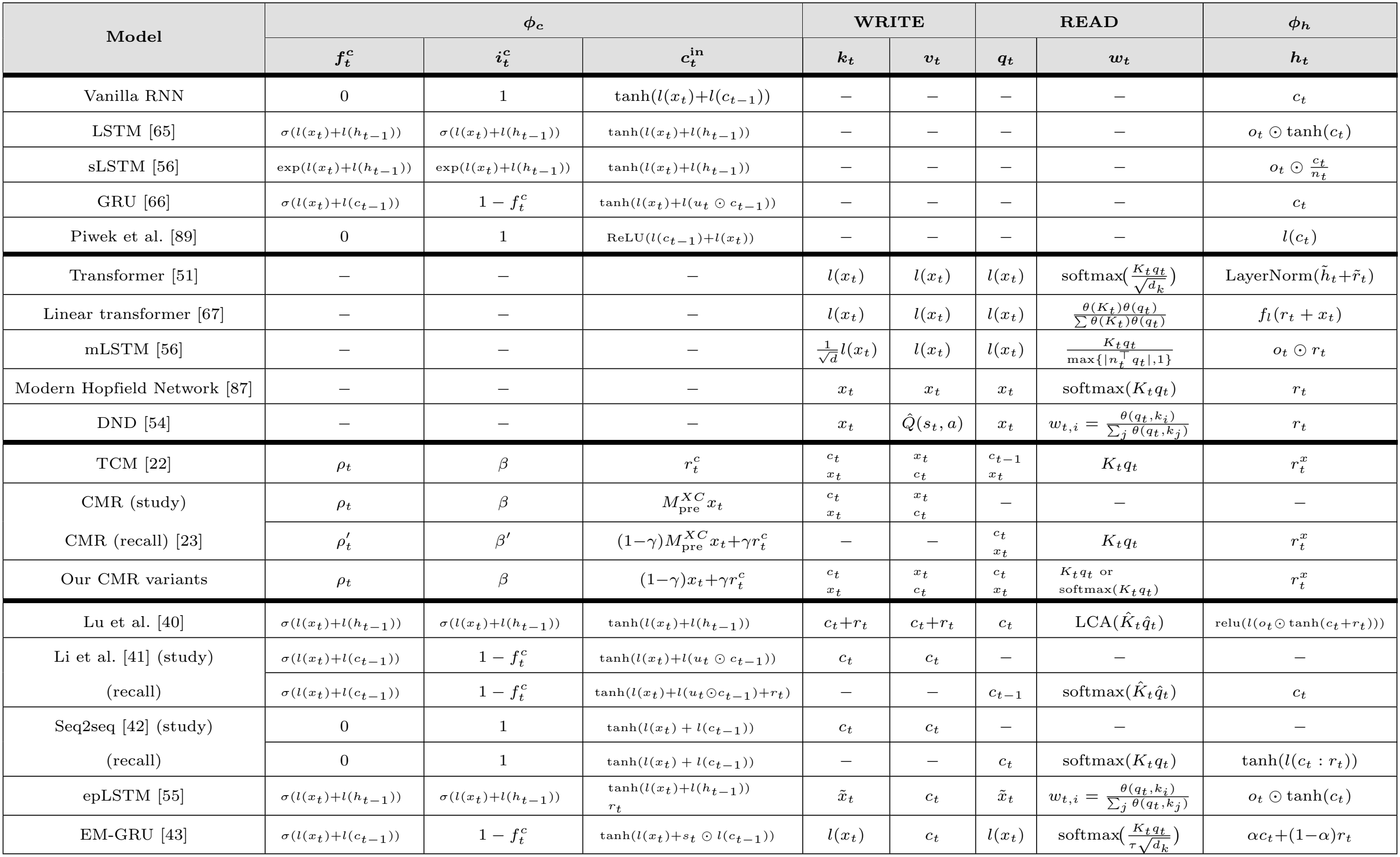
Existing memory models expressed in a common notation. See Models detailed for the notation. The table lists the components that define each model’s state update, write, and read operations. For all models with an episodic memory, the READ operation is performed as 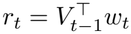. Notation: *l*(·): learned linear map; ⊙ : element-wise product. Absent components are indicated by “−“. Notes and details for specific models are provided below the table, including variations to the equations in Models detailed.

| **Model** | ***ϕ<sub>c</sub>*** |  |  | **WRITE** |  | **READ** |  | ***ϕ<sub>h</sub>*** |
|  | ***f<sub>t</sub><sup>c</sup>*** | ***i<sub>t</sub><sup>c</sup>*** | ***c<sub>t</sub>*<sup>in</sup>** | ***k<sub>t</sub>*** | ***v<sub>t</sub>*** | ***q<sub>t</sub>*** | ***w<sub>t</sub>*** | ***h<sub>t</sub>*** |
|---|---|---|---|---|---|---|---|---|
| Vanilla RNN | 0 | 1 | tanh(*l*(*x<sub>t</sub>*)+*l*(*c<sub>t−1</sub>*)) | − | − | − | − | *c<sub>t</sub>* |
| LSTM [65] | *σ*(*l*(*x<sub>t</sub>*)+*l*(*h<sub>t−1</sub>*)) | *σ*(*l*(*x<sub>t</sub>*)+*l*(*h<sub>t−1</sub>*)) | tanh(*l*(*x<sub>t</sub>*)+*l*(*h<sub>t−1</sub>*)) | − | − | − | − | *o<sub>t</sub>* ⊙ tanh(*c<sub>t</sub>*) |
| sLSTM [56] | exp(*l*(*x<sub>t</sub>*)+*l*(*h<sub>t−1</sub>*)) | exp(*l*(*x<sub>t</sub>*)+*l*(*h<sub>t−1</sub>*)) | tanh(*l*(*x<sub>t</sub>*)+*l*(*h<sub>t−1</sub>*)) | − | − | − | − | $o_t \odot \frac{c_t}{n_t}$ |
| GRU [66] | *σ*(*l*(*x<sub>t</sub>*)+*l*(*c<sub>t−1</sub>*)) | 1 − *f<sub>t</sub><sup>c</sup>* | tanh(*l*(*x<sub>t</sub>*)+*l*(*u<sub>t</sub>* ⊙ *c<sub>t−1</sub>*)) | − | − | − | − | *c<sub>t</sub>* |
| Piwek et al. [89] | 0 | 1 | ReLU(*l*(*c<sub>t−1</sub>*)+*l*(*x<sub>t</sub>*)) | − | − | − | − | *l*(*c<sub>t</sub>*) |
| Transformer [51] | − | − | − | *l*(*x<sub>t</sub>*) | *l*(*x<sub>t</sub>*) | *l*(*x<sub>t</sub>*) | $\text{softmax}(\frac{K_t q_t}{\sqrt{d_k}})$ | LayerNorm(*h̃<sub>t</sub>*+*r̃<sub>t</sub>*) |
| Linear transformer [67] | − | − | − | *l*(*x<sub>t</sub>*) | *l*(*x<sub>t</sub>*) | *l*(*x<sub>t</sub>*) | $\frac{\theta(K_t)\theta(q_t)}{\sum \theta(K_t)\theta(q_t)}$ | *f<sub>l</sub>*(*r<sub>t</sub>* + *x<sub>t</sub>*) |
| mLSTM [56] | − | − | − | $\frac{1}{\sqrt{d}} l(x_t)$ | *l*(*x<sub>t</sub>*) | *l*(*x<sub>t</sub>*) | $\frac{K_t q_t}{\max\{\|n_t^\top q_t\|,1\}}$ | *o<sub>t</sub>* ⊙ *r<sub>t</sub>* |
| Modern Hopfield Network [87] | − | − | − | *x<sub>t</sub>* | *x<sub>t</sub>* | *x<sub>t</sub>* | softmax(*K<sub>t</sub>q<sub>t</sub>*) | *r<sub>t</sub>* |
| DND [54] | − | − | − | *x<sub>t</sub>* | *Q̂*(*s<sub>t</sub>*, *a*) | *x<sub>t</sub>* | $w_{t,i} = \frac{\theta(q_t,k_i)}{\sum_j \theta(q_t,k_j)}$ | *r<sub>t</sub>* |
| TCM [22] | *ρ<sub>t</sub>* | *β* | *r<sub>t</sub><sup>c</sup>* | *c<sub>t</sub>*<br>*x<sub>t</sub>* | *x<sub>t</sub>*<br>*c<sub>t</sub>* | *c<sub>t−1</sub>*<br>*x<sub>t</sub>* | *K<sub>t</sub>q<sub>t</sub>* | *r<sub>t</sub><sup>x</sup>* |
| CMR (study) | *ρ<sub>t</sub>* | *β* | *M*<sub>pre</sub><sup>*XC*</sup>*x<sub>t</sub>* | *c<sub>t</sub>*<br>*x<sub>t</sub>* | *x<sub>t</sub>*<br>*c<sub>t</sub>* | − | − | − |
| CMR (recall) [23] | *ρ*′<sub>*t*</sub> | *β*′ | (1−*γ*)*M*<sub>pre</sub><sup>*XC*</sup>*x<sub>t</sub>*+*γr<sub>t</sub><sup>c</sup>* | − | − | *c<sub>t</sub>*<br>*x<sub>t</sub>* | *K<sub>t</sub>q<sub>t</sub>* | *r<sub>t</sub><sup>x</sup>* |
| Our CMR variants | *ρ<sub>t</sub>* | *β* | (1−*γ*)*x<sub>t</sub>*+*γr<sub>t</sub><sup>c</sup>* | *c<sub>t</sub>*<br>*x<sub>t</sub>* | *x<sub>t</sub>*<br>*c<sub>t</sub>* | *c<sub>t</sub>*<br>*x<sub>t</sub>* | *K<sub>t</sub>q<sub>t</sub>* or<br>softmax(*K<sub>t</sub>q<sub>t</sub>*) | *r<sub>t</sub><sup>x</sup>* |
| Lu et al. [40] | *σ*(*l*(*x<sub>t</sub>*)+*l*(*h<sub>t−1</sub>*)) | *σ*(*l*(*x<sub>t</sub>*)+*l*(*h<sub>t−1</sub>*)) | tanh(*l*(*x<sub>t</sub>*)+*l*(*h<sub>t−1</sub>*)) | *c<sub>t</sub>*+*r<sub>t</sub>* | *c<sub>t</sub>*+*r<sub>t</sub>* | *c<sub>t</sub>* | LCA(*K̂<sub>t</sub>q̂<sub>t</sub>*) | relu(*l*(*o<sub>t</sub>*⊙tanh(*c<sub>t</sub>*+*r<sub>t</sub>*))) |
| Li et al. [41] (study) | *σ*(*l*(*x<sub>t</sub>*)+*l*(*c<sub>t−1</sub>*)) | 1 − *f<sub>t</sub><sup>c</sup>* | tanh(*l*(*x<sub>t</sub>*)+*l*(*u<sub>t</sub>* ⊙ *c<sub>t−1</sub>*)) | *c<sub>t</sub>* | *c<sub>t</sub>* | − | − | − |
| (recall) | *σ*(*l*(*x<sub>t</sub>*)+*l*(*c<sub>t−1</sub>*)) | 1 − *f<sub>t</sub><sup>c</sup>* | tanh(*l*(*x<sub>t</sub>*)+*l*(*u<sub>t</sub>*⊙*c<sub>t−1</sub>*)+*r<sub>t</sub>*) | − | − | *c<sub>t−1</sub>* | softmax(*K̂<sub>t</sub>q̂<sub>t</sub>*) | *c<sub>t</sub>* |
| Seq2seq [42] (study) | 0 | 1 | tanh(*l*(*x<sub>t</sub>*) + *l*(*c<sub>t−1</sub>*)) | *c<sub>t</sub>* | *c<sub>t</sub>* | − | − | − |
| (recall) | 0 | 1 | tanh(*l*(*x<sub>t</sub>*) + *l*(*c<sub>t−1</sub>*)) | − | − | *c<sub>t</sub>* | softmax(*K<sub>t</sub>q<sub>t</sub>*) | tanh(*l*(*c<sub>t</sub>* : *r<sub>t</sub>*)) |
| epLSTM [55] | *σ*(*l*(*x<sub>t</sub>*)+*l*(*h<sub>t−1</sub>*)) | *σ*(*l*(*x<sub>t</sub>*)+*l*(*h<sub>t−1</sub>*)) | tanh(*l*(*x<sub>t</sub>*)+*l*(*h<sub>t−1</sub>*))<br>*r<sub>t</sub>* | *x̃<sub>t</sub>* | *c<sub>t</sub>* | *x̃<sub>t</sub>* | $w_{t,i} = \frac{\theta(q_t,k_i)}{\sum_j \theta(q_t,k_j)}$ | *o<sub>t</sub>* ⊙ tanh(*c<sub>t</sub>*) |
| EM-GRU [43] | *σ*(*l*(*x<sub>t</sub>*)+*l*(*c<sub>t−1</sub>*)) | 1 − *f<sub>t</sub><sup>c</sup>* | tanh(*l*(*x<sub>t</sub>*)+*s<sub>t</sub>* ⊙ *l*(*c<sub>t−1</sub>*)) | *l*(*x<sub>t</sub>*) | *c<sub>t</sub>* | *l*(*x<sub>t</sub>*) | $\text{softmax}(\frac{K_t q_t}{\tau\sqrt{d_k}})$ | *αc<sub>t</sub>*+(1−*α*)*r<sub>t</sub>* |

In models from Table S1, several variations are worth noting explicitly:

- **Positional encoding**. Some models [51, 67] use positional encoding to capture temporal relations between inputs in a sequence. This consists of adding a fixed or learned encoding of each input’s position in the sequence to *x*_*t*_, giving the model access to timestep information.
- **Gated writing**. Some models have a mechanism to decrease the memory traces corresponding to older inputs relative to recent ones when writing to *M*_*t*_, using a forget gate, and to tune how much importance to give to the newly generated key-value pair, using an input gate. These gates can be fixed scalars [22, 23], or learned [56].
- **Compact memory representations**. Depending on the READ operation used, storing growing matrices of keys and values explicitly is not necessary, and a compact representation for *M*_*t*_ can be used instead. For instance, we have *M*_*t*_ ∈ R^*D×D*^ in [22, 23, 56, 67], which use 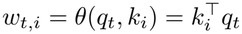 i.e. dot product similarity. Expressing such models as growing lists of keys and values is nonetheless functionally equivalent, and makes comparison across models easier.
- **Write-then-read**. Some models do the WRITE operation before the READ operation, such as the Transformer [51] with current token attending to itself. In this case, we can simply write 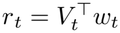 instead of 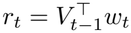.

Model specific details and comments:

- **Vanilla RNN**: no gate structure; 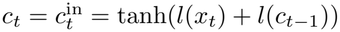 directly.
- **LSTM** [65]: *o*_*t*_ = *σ*(*l*(*x*_*t*_) + *l*(*h*_*t−*1_)).
- **sLSTM** [56]: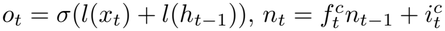.
- **GRU** [66]: the reset gate *u*_*t*_ = *σ*(*l*(*x*_*t*_) + *l*(*c*_*t−*1_)) modulates the recurrent term in 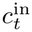.
- **Transformer** [51]: 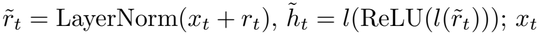 includes positional encoding.
- **Linear transformer** [67]: *θ*(*x*) = elu(*x*) + 1, and the function *f*_*l*_ can typically be implemented by a two-layer feedforward network.
- **mLSTM** [56]: *o*_*t*_ = *σ*(*l*(*x*_*t*_)), *n*_*t*_ = *f*_*t*_*n*_*t−*1_ + *i*_*t*_*k*_*t*_, where *f*_*t*_ and *i*_*t*_ are forget and input gates for *M*_*t*_, respectively.
- **Modern Hopfield Network** [87]: no recurrent context state (*c*_*t*_), purely content-addressable; keys and values are unprojected copies of the input. Typically, during recall, *x*_*t*_ is a partial or noisy version of a previously stored pattern.
- **DND** [54]: proposed for reinforcement learning; *v*_*t*_ stores a bootstrapped action-value estimate 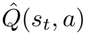 for the current state, and *x*_*t*_ is an embedding of the observation. The kernel is 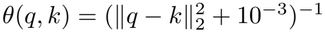, and *w*_*t,i*_ above is restricted to the *n* nearest neighbors of *q*_*t*_.
- **TCM** [22]: the two stacked entries in WRITE and READ correspond to *M* ^*CX*^ (top) and *M* ^*XC*^ (bottom) respectively. The vector 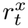 is the retrieved item representation (top memory write and read); 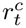 is the retrieved context (bottom memory write and read). The WRITE and READ operations for *M* ^*XC*^ are simplified here, they are in fact more complex than a simple outer-product accumulation: 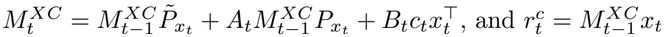. *β* is a fixed free parameter; *ρ*_*t*_ enforces ∥*c*_*t*_∥ = 1.
- **CMR** [23]: the free parameter *γ* weights pre-experimental vs. retrieved context in the recall phase. The two stacked entries in WRITE and READ correspond to *M* ^*CX*^ (top) and *M* ^*XC*^ (bottom).
- [40]: LCA = Leaky Competing Accumulator on cosine similarities of *n* nearest neighbors, with learned gating weights *g*_*t*_ = *σ*(*l*(concat(*h̃*_*t*_, *c*_*t*_))); *o*_*t*_ = *σ*(*l*(*x*_*t*_) + *l*(*h*_*t−*1_)). Notation: 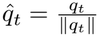 and 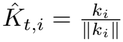.
- [41]: in the READ operation, 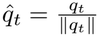 and 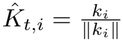. In recall, *r*_*t*_ from memory is added into the recurrent term of 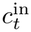.
- [42]: The parameters in the linear transformations (*l*) are different between the study and recall phase. Also, during the recall phase, *x*_*t*_ is set to be the previously recalled item.
- **epLSTM** [55]: LSTM-like recurrence with an additional episodic term gated separately,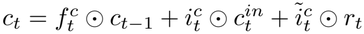, shown as the second line in the 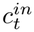 column. Memory is written once at the end of a task/episode rather than every step, while reads happen every step. The kernel *θ* and nearest-neighbor restriction are the same as in DND.
- [43]: GRU-like recurrence augmented with a transformer-style key/value memory; *τ* is a softmax temperature, and *h*_*t*_ linearly interpolates between the recurrent state and the retrieved memory content via *α*.

**Fig S1.**
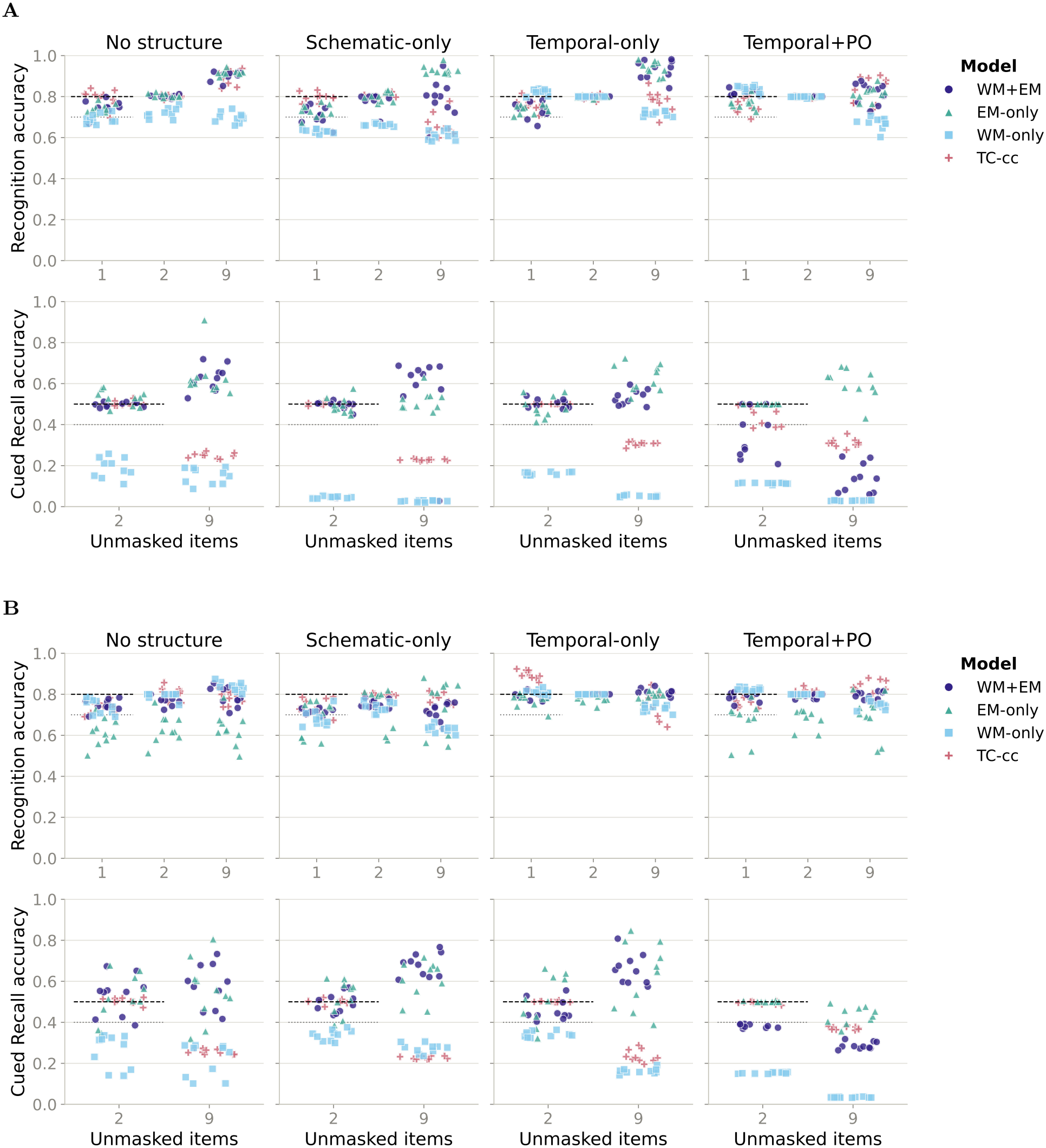
Performance achieved by models at the selected training epoch. As described in Training and testing detailed, for each model we select the epoch whose accuracy is closest to the target human accuracy; this is the epoch used to compute the effect sizes reported in Fig 3 and Fig 4. Here we report the actual accuracy achieved by the selected models, for different numbers of unmasked (visible) items per study observation. Dashed lines indicate the target accuracy, and dotted lines indicate the minimal accuracy required to be considered in main analyses. **A**. Performance of models trained on all tasks. Epoch selection was based on accuracy with 2 unmasked items only; performance with 1 and 9 unmasked items is shown for the same selected model, for comparison. **B**. Performance of models trained on a single task. Not all models reach the target accuracy. Top row: models were trained on recognition. Bottom row: models were trained on cued recall.

**Fig S2.**
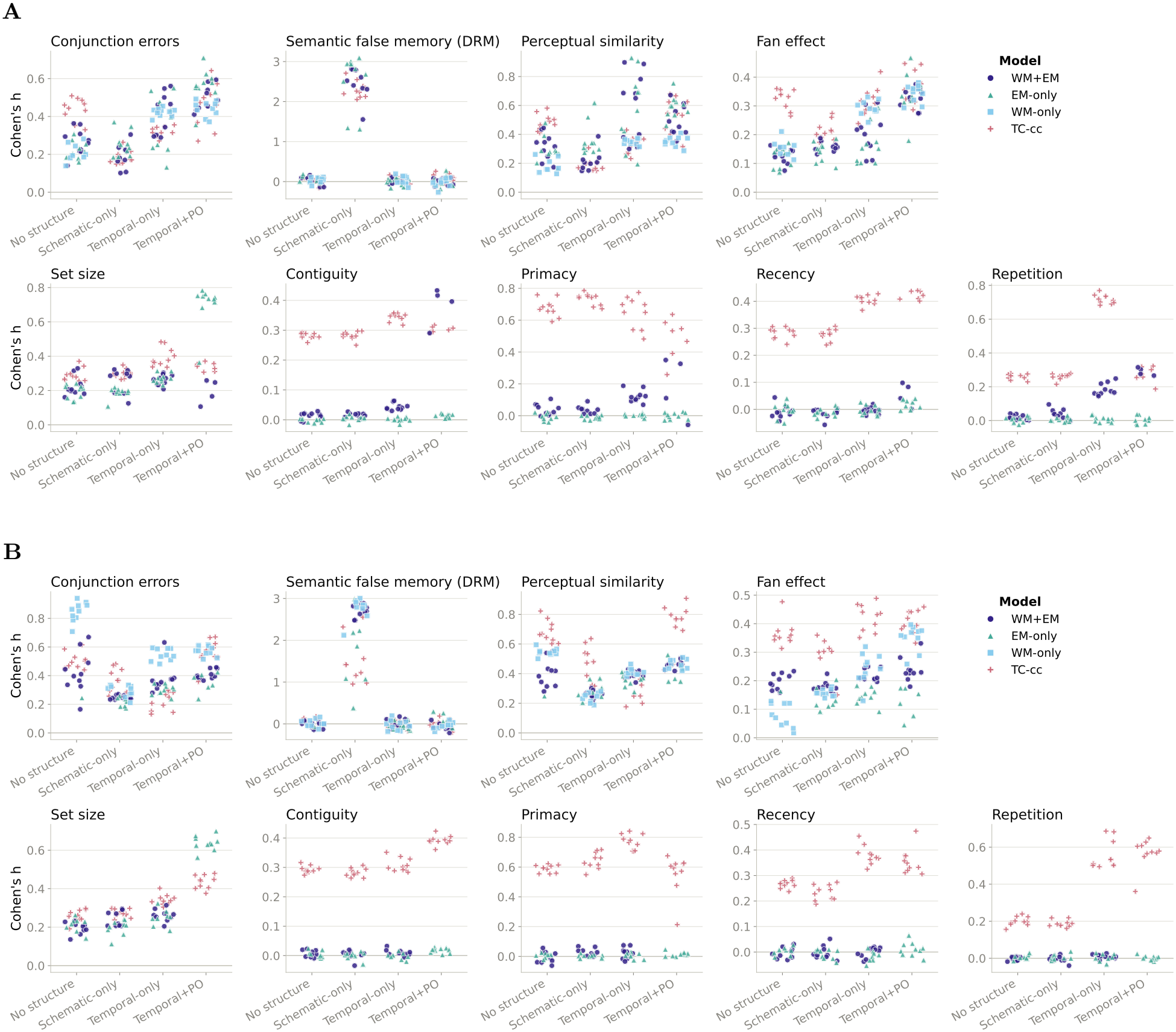
All results for different model architectures trained in different input regimes. For each model and training regime, we select the training epoch closest to the target accuracy (see Training and testing detailed). Multiple dots show repetitions with different random initializations. **A**. Presence of phenomena in models trained on all tasks. **B**. Presence of phenomena in models trained on a single task. Top row: models were trained on recognition. Bottom row: models were trained on cued recall.

**Fig S3.**
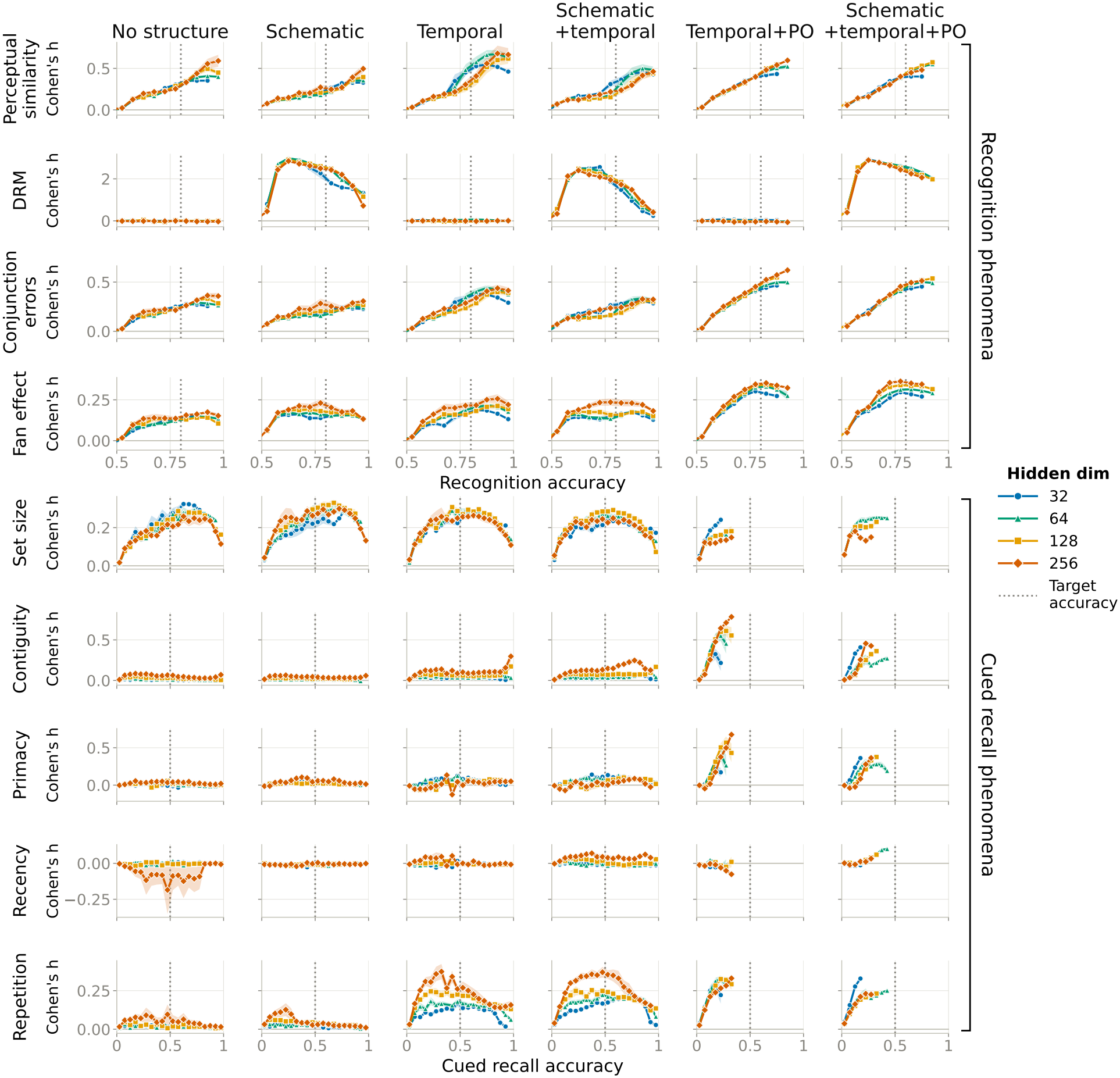
WM+EM model: effect sizes as a function of test accuracy, for different model sizes and training regimes. Cohen’s *h* of each phenomenon (rows) during training of the WM+EM model, as a function of the test accuracy on the relevant task (recognition for top group, cued recall for bottom group). Columns correspond to different training regimes, and curves show different hidden dimensions of the model. Points are binned by accuracy (bin of width 0.05). Each run was repeated 10 times, and we report the mean ± SEM over repetitions. Bins reached by fewer than 3 repetitions are not shown. For different hidden sizes *d* (default to 64 in main analyses), the learning rate was scaled as 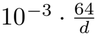.

**Fig S4.**
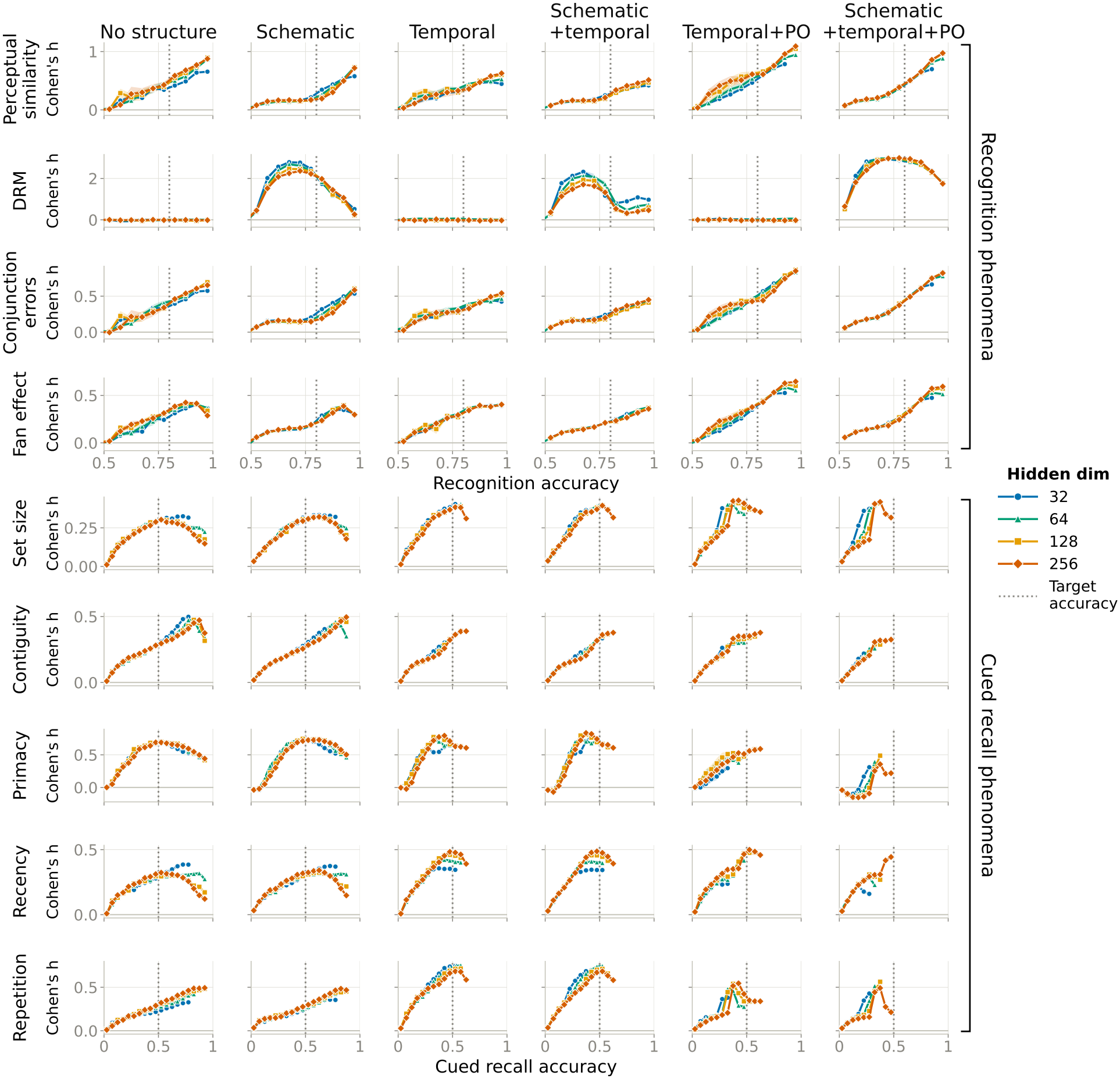
TC-cc model: effect sizes as a function of test accuracy, for different model sizes and training regimes. Same procedure as in Fig S3 for the TC-cc model.

**Fig S5.**
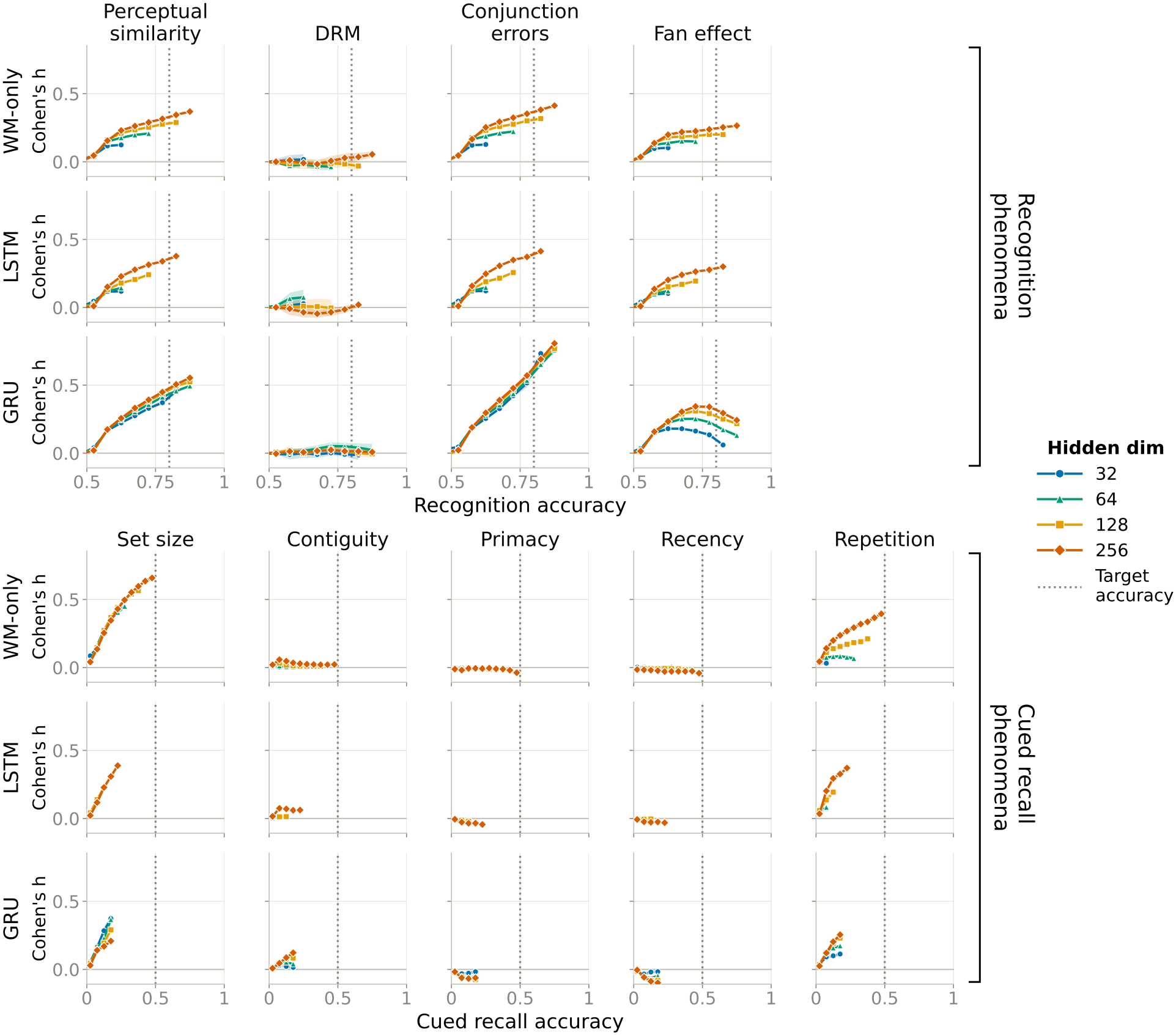
Effect sizes as a function of test accuracy for working-memory-only models. WM-only, LSTM and GRU models (rows) were trained without input structure. Curves show different hidden dimensions of the model. Columns correspond to different phenomena. We used the same binning procedure as in Fig S3.

**Fig S6.**
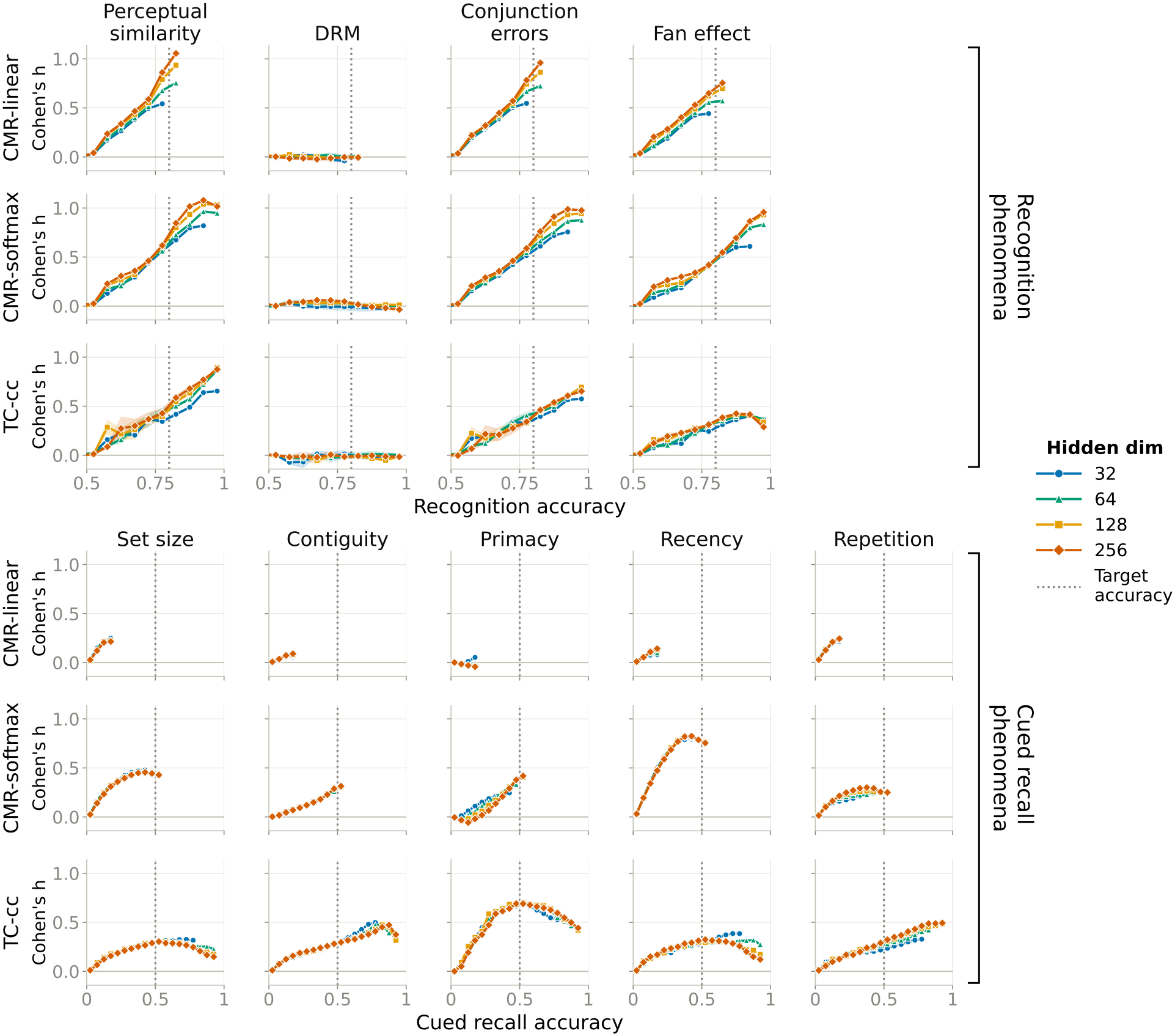
Effect sizes as a function of test accuracy for CMR variants and the TC-cc model. CMR variants (described in Temporal context variants) and the TC-cc model were trained without input structure. Curves show different hidden dimensions of the model. Columns correspond to different phenomena. We used the same binning procedure as in Fig S3.

**Fig S7.**
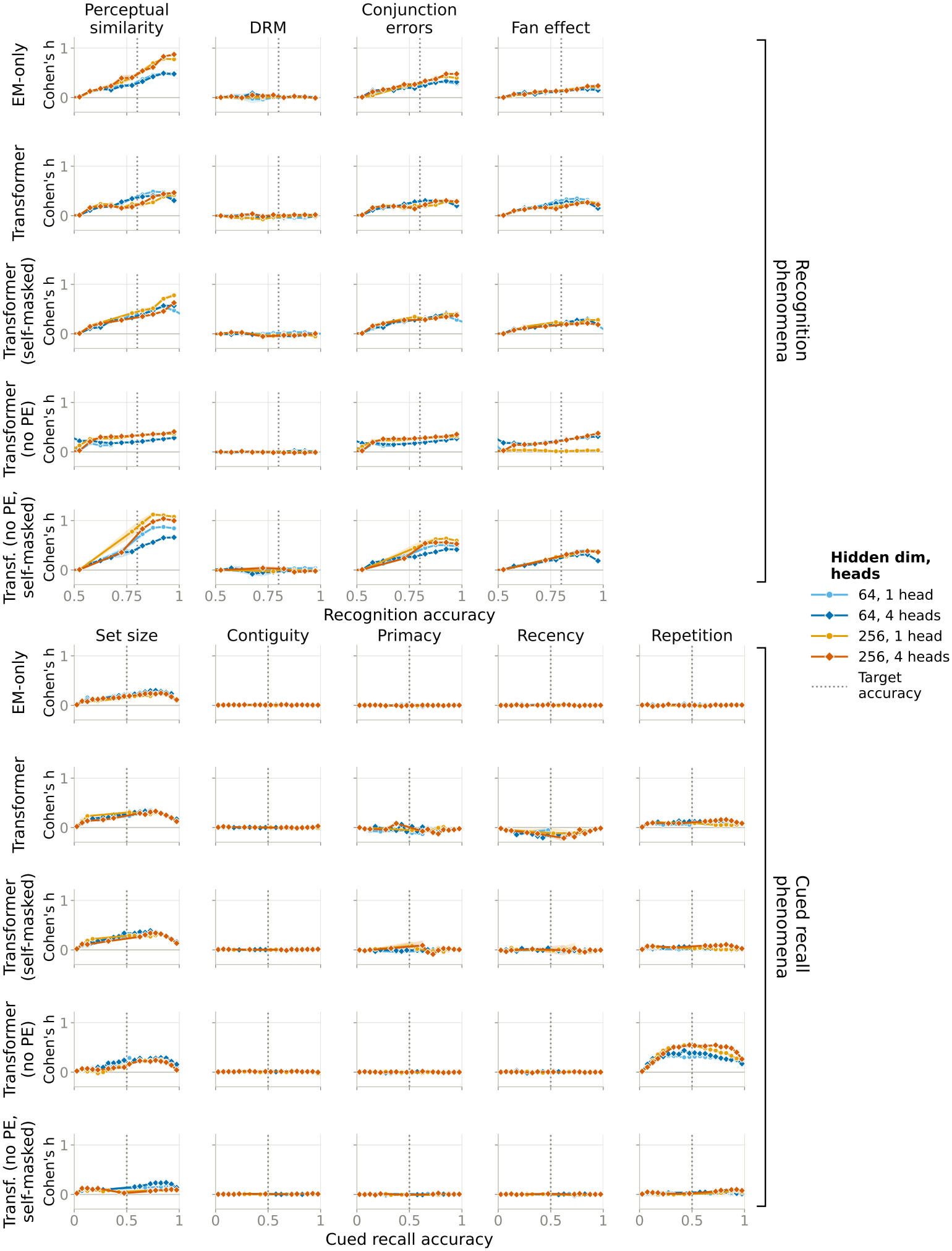
Effect sizes as a function of test accuracy for episodic-memory-only models. EM-only and Transformer models (rows), with and without positional encoding (PE), were trained without input structure, with a hidden dimension of 64 or 256 and 1 or 4 heads. Columns correspond to different phenomena. We used the same binning procedure as in Fig S3. In the standard Transformer, the recall cue attends to its own position as well as to the study views, i.e. the cue is written to memory before being read out (write-then-read). The cue therefore competes with the study views for retrieval weight, and a target view that was studied twice gets a larger share of it, which produces a repetition effect (most visible without PE). In the self-masked Transformers, the cue cannot attend to its own position, so it reads the stored study views before being written (read-then-write), as in the EM-only model, suppressing the repetition effect. Transformers with PE also show small, noisy primacy and recency effects, which disappear without PE, since serial position is then not available to the model.

**Fig S8.**
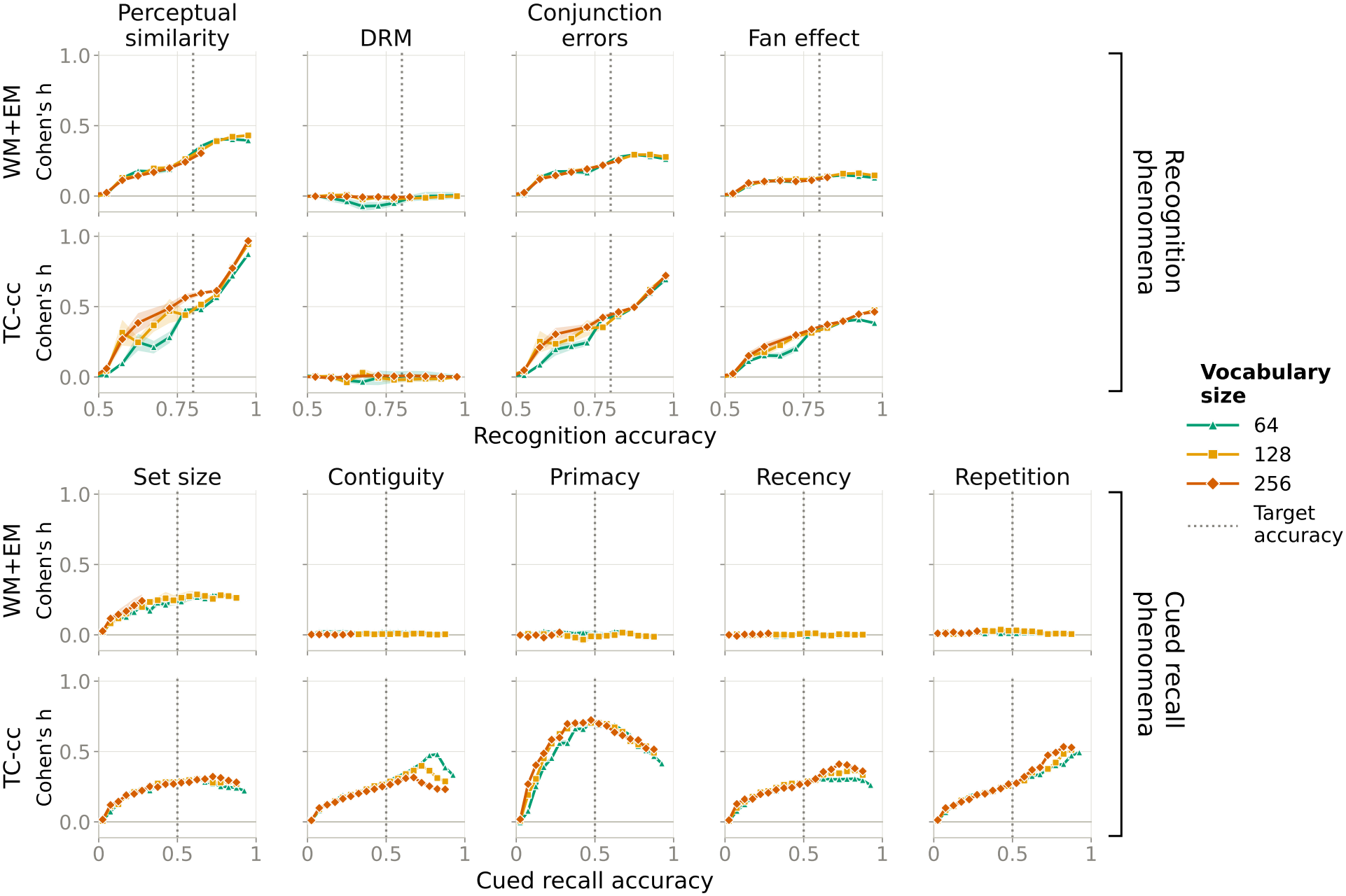
Effect of the vocabulary size. WM+EM and TC-cc models (rows) were trained without input structure, with a vocabulary of 64, 128 or 256 items (4 schemas in all cases). Columns correspond to different phenomena. We used the same binning procedure as in Fig S3.

**Fig S9.**
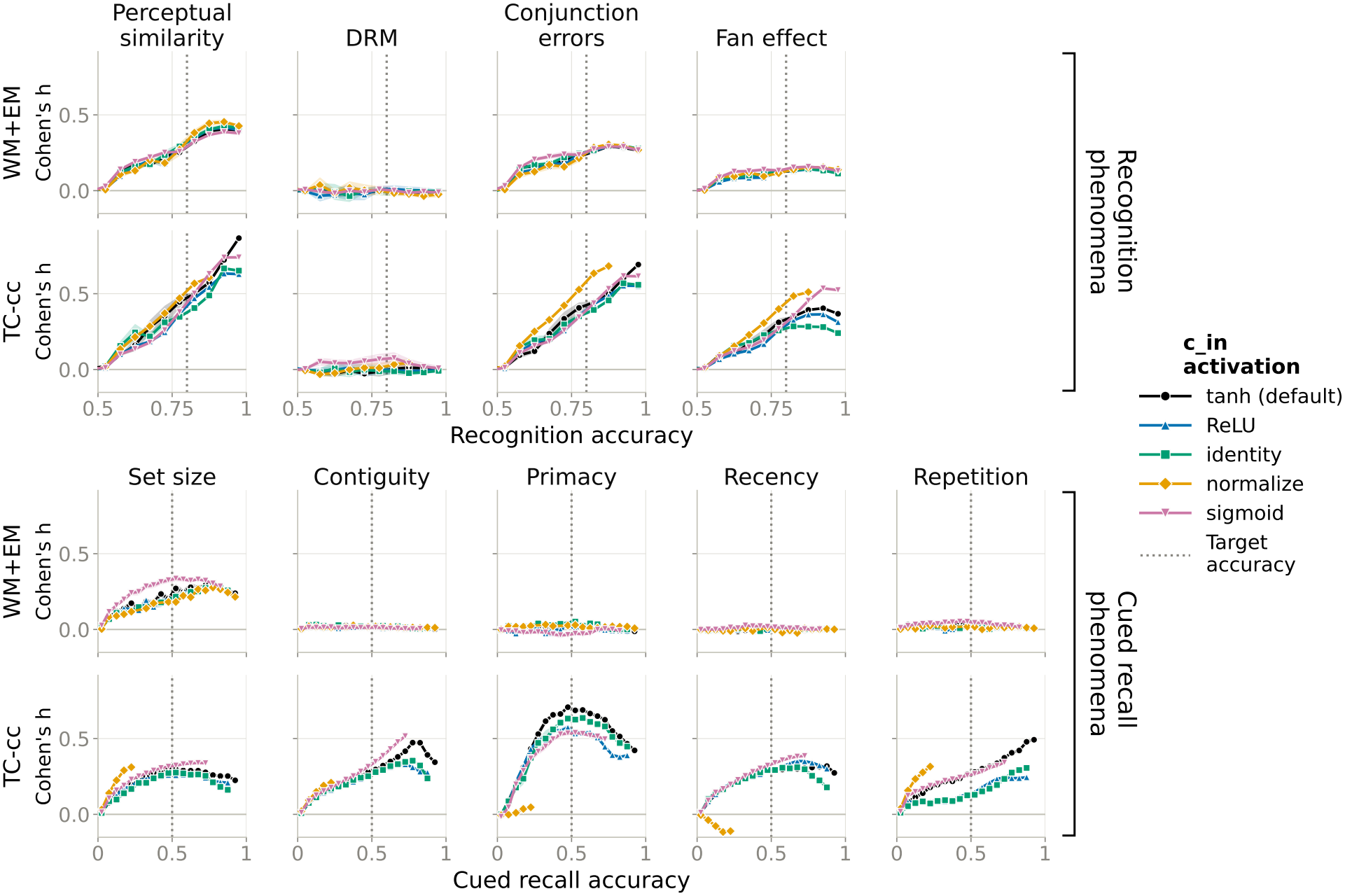
Effect of the activation function. WM+EM and TC-cc models (rows) were trained without input structure, with different activation functions applied to the context input 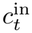. Columns correspond to different phenomena. We used the same binning procedure as in Fig S3. Except for the normalization activation function with the TC-cc model, results remain stable.

**Fig S10.**
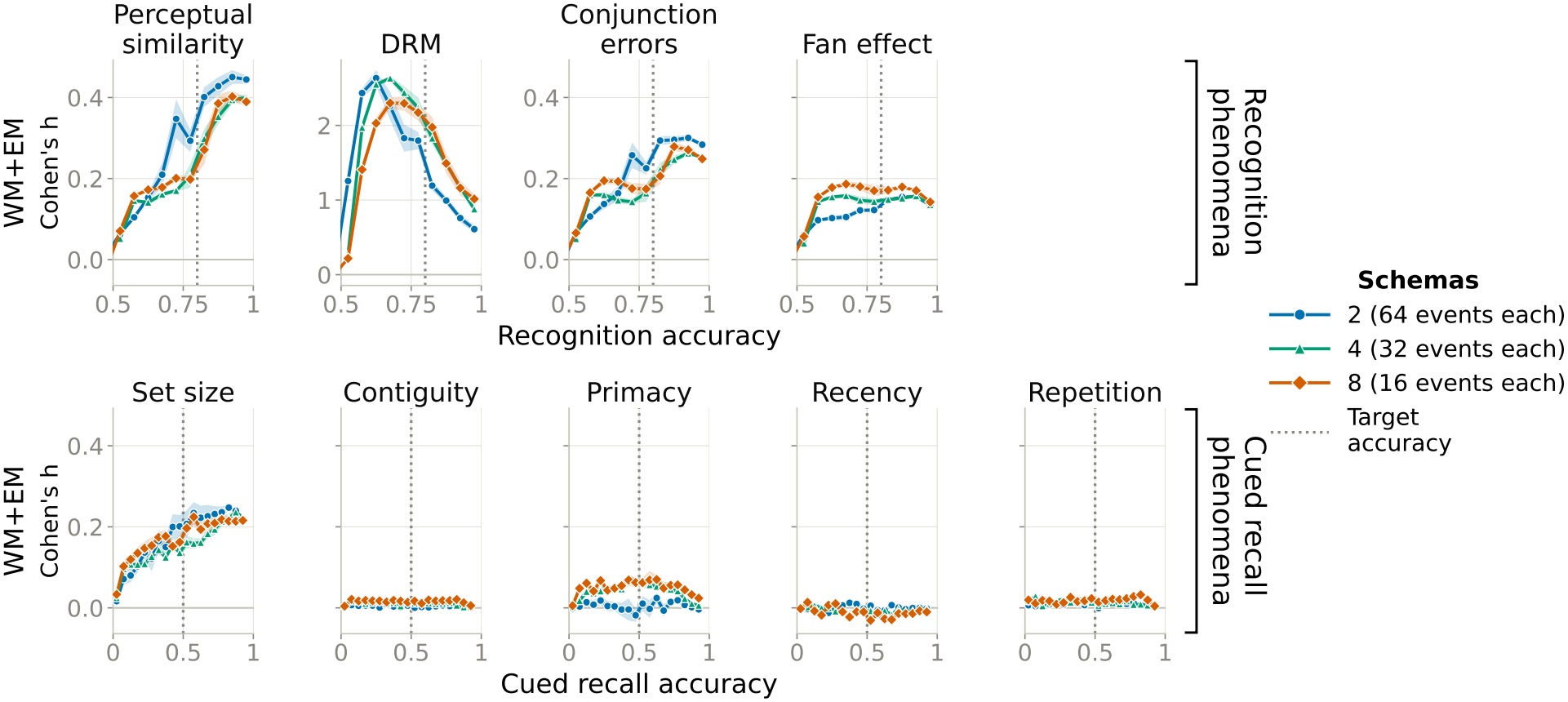
Effect of the number of schemas. The WM+EM model was trained with schematic structure and a vocabulary of 128 items, split into 2, 4 or 8 schemas (64, 32 or 16 items per schema). Different columns correspond to different phenomena. The y-axis is shared by all panels except DRM. We used the same binning procedure as in Fig S3.

**Fig S11.**
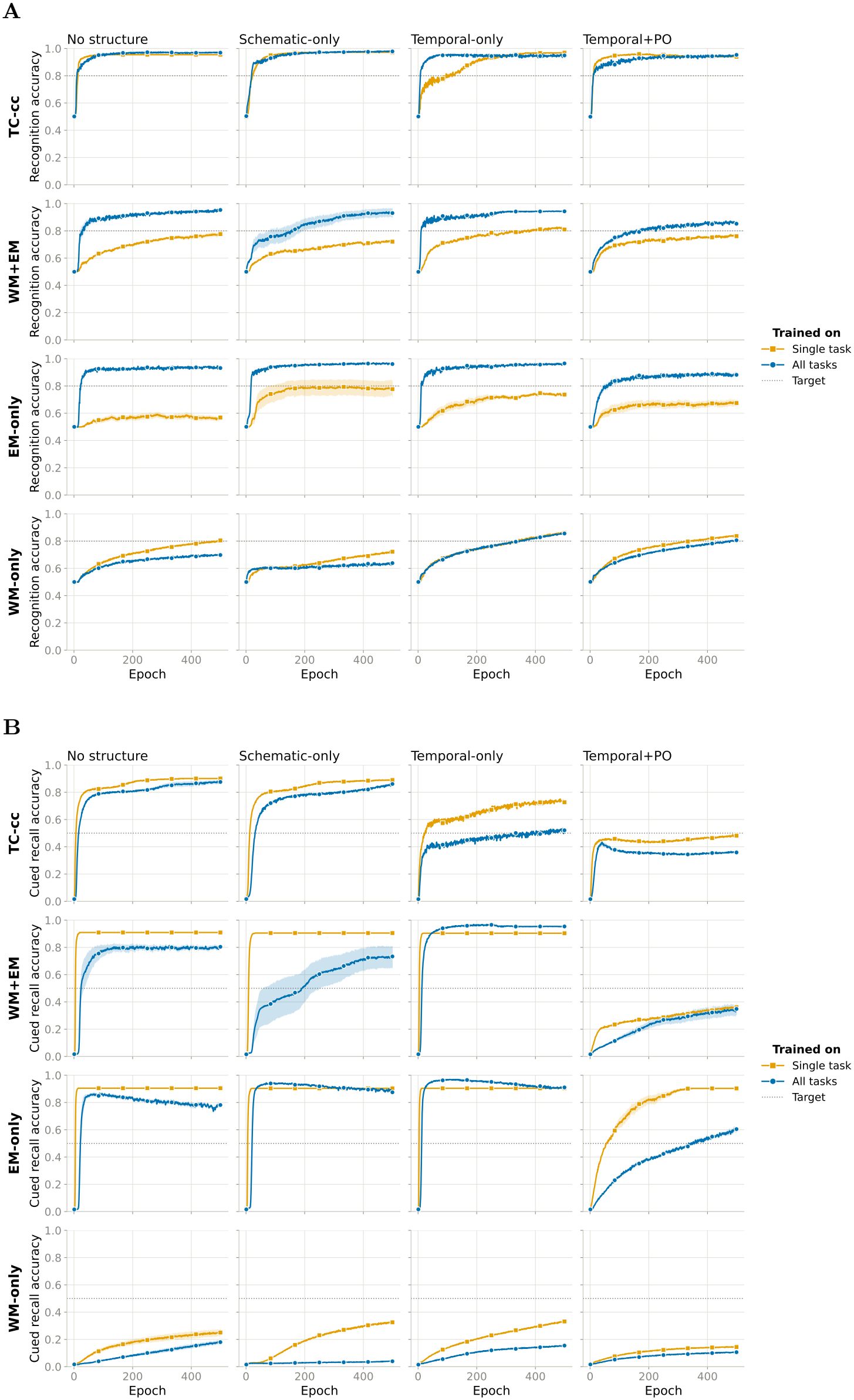
Single-task vs multi-task training. Test accuracy (with two unmasked items) during training for models (rows) trained on the tested task only or on all tasks. Columns correspond to different input structures. Each run was repeated 10 times, and we report the mean ± SEM over repetitions. When models reached 0.95 accuracy, the training was stopped early. Repetitions that stopped early keep their last value for computing the average over repetitions. **A**. Recognition test accuracy. **B**. Cued recall test accuracy.

**Fig S12.**
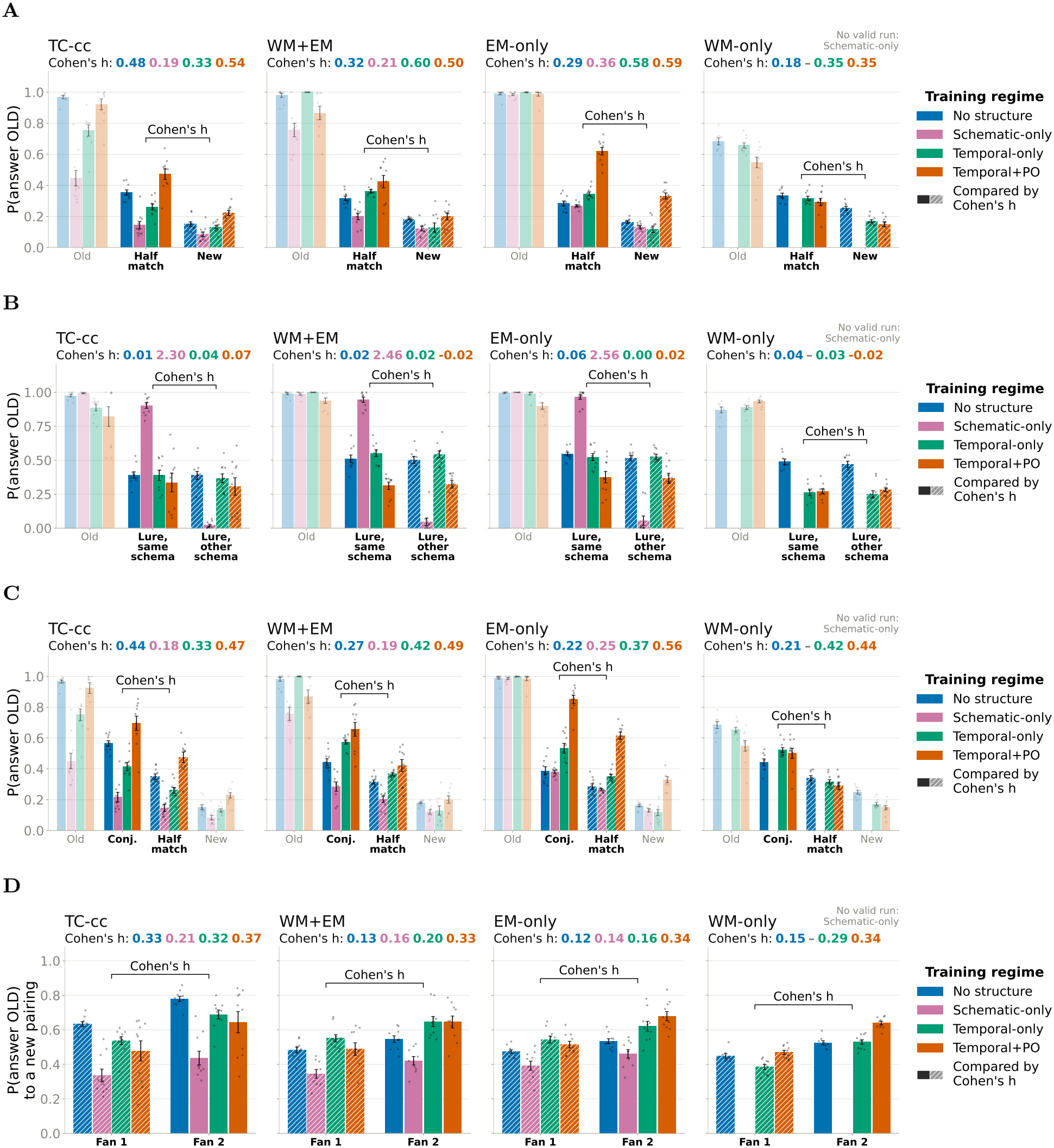
Detailed plots of phenomena based on recognition. Models were trained on all tasks, in different training regimes (colors). Columns correspond to different models. Each run was repeated 10 times. For each repetition, models were tested at the epoch closest to the target recognition accuracy (0.8). Repetitions that never came within 0.1 of the target are excluded. We report the mean ± SEM over repetitions, and dots represent single repetitions. The two conditions compared by Cohen’s *h* are highlighted, and the computed values are shown above. **A**. Perceptual similarity: probability of answering OLD to old, half-matching and new cues. **B**. Semantic false memory (DRM): probability of answering OLD to lures from the same or another schema. **C**. Conjunction errors: probability of answering OLD to old, conjunction, half-matching and new cues. **D**. Fan effect: probability of answering OLD to a new pair containing an item associated with one (fan 1) or two (fan 2) other items in the study sequence.

**Fig S13.**
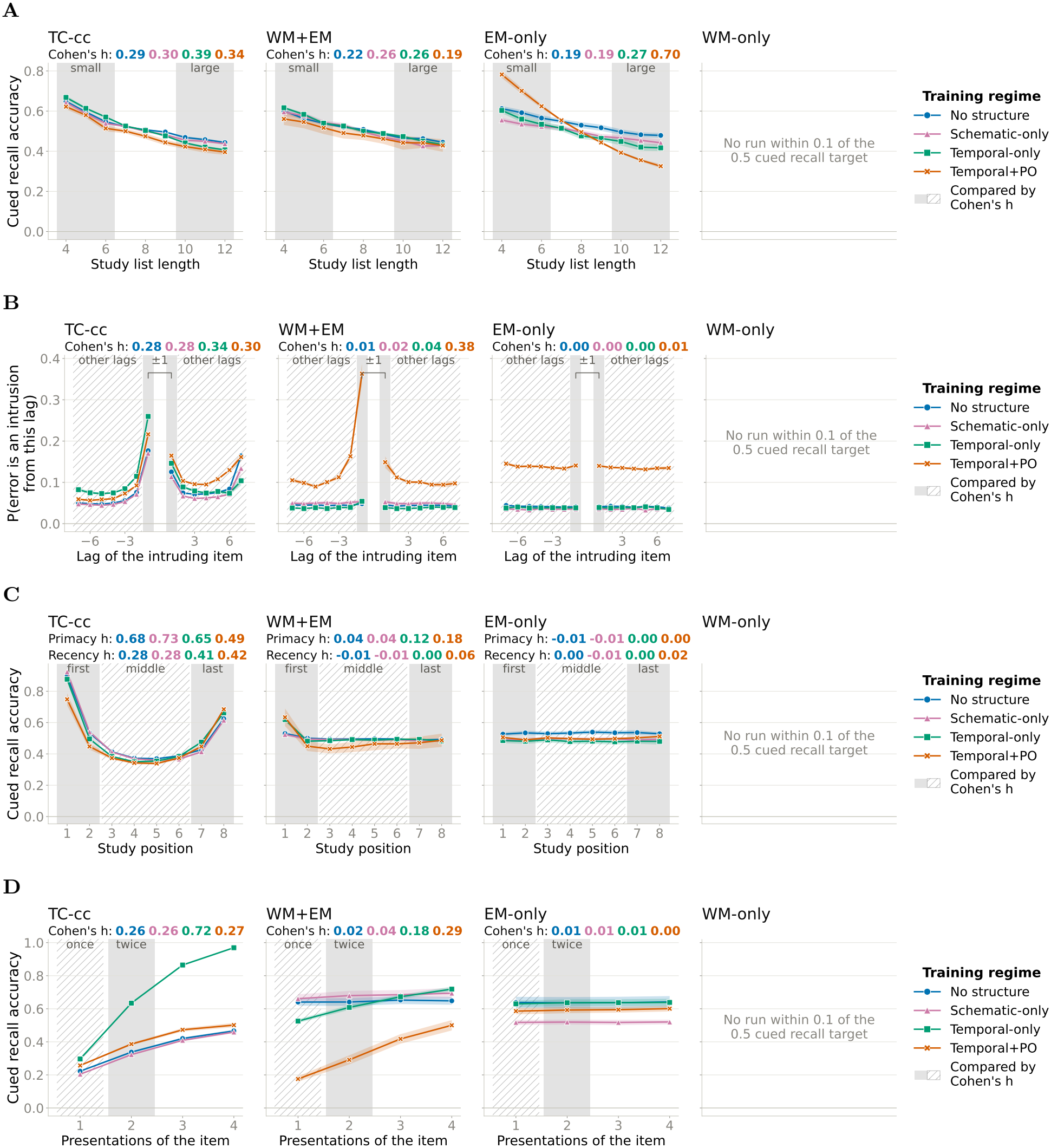
Detailed plots of phenomena based on cued recall. Models were trained on all tasks, in different training regimes (colors). Columns correspond to different models. Each run was repeated 10 times. For each repetition, models were tested at the epoch closest to the target cued recall accuracy (0.5). Repetitions that never came within 0.1 of the target are excluded. We report the mean ± SEM over repetitions, and dots represent single repetitions. The two conditions compared by Cohen’s *h* are highlighted, and the computed values are shown above. **A**. Set size: cued recall accuracy as a function of the study list length. **B**. Contiguity: among recall errors, probability that the answer is the item studied at a given lag from the cued item. **C**. Primacy and recency: cued recall accuracy as a function of the study position. **D**. Repetition: cued recall accuracy for items studied once or repeated.

**Fig S14.**
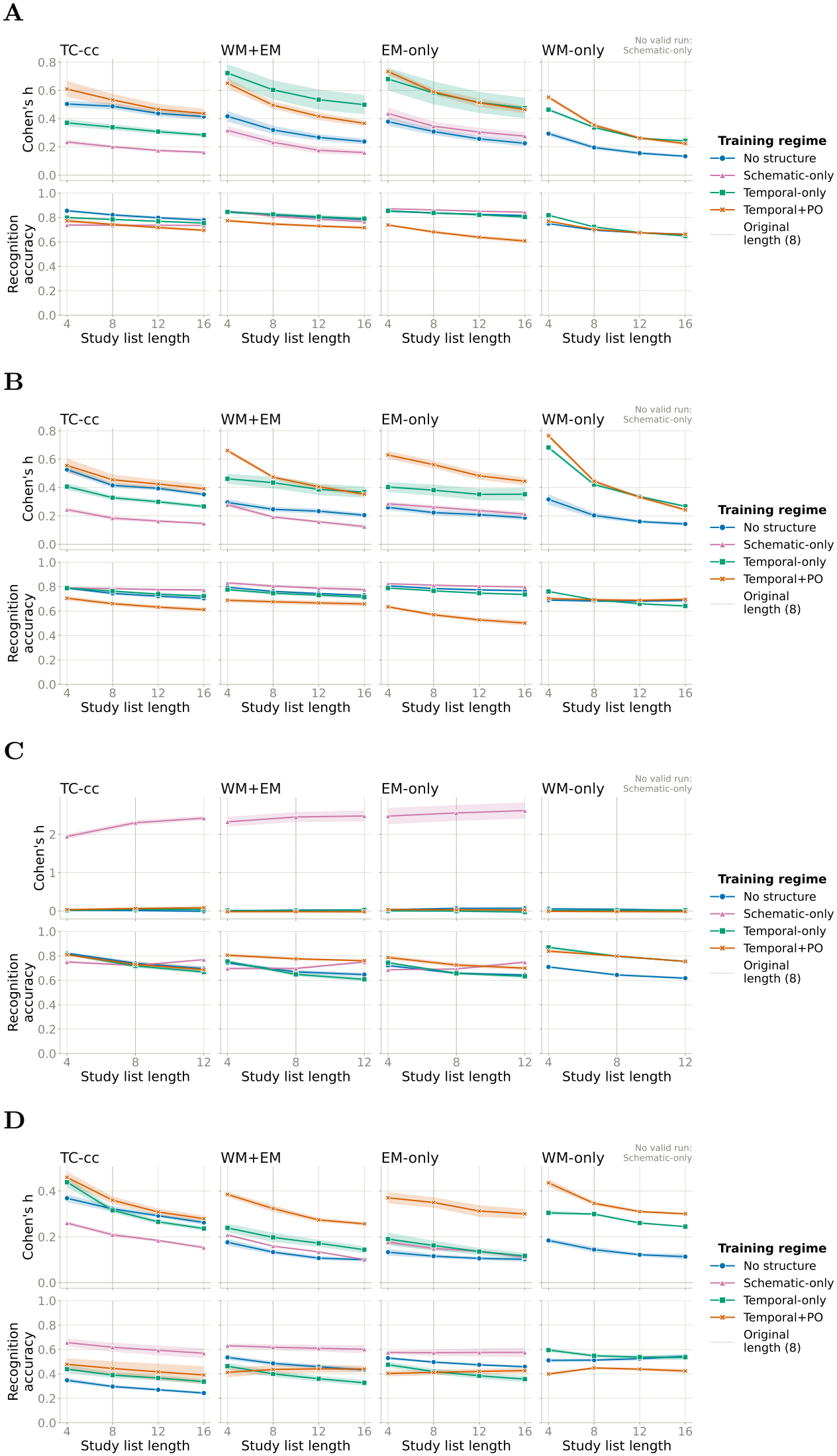
Effect of the length of the study list (1/2). In the main text, phenomena were evaluated with study lists of length 8. Here, we evaluate them across different lengths (4,8,12,16). Top rows show Cohen’s *h*, bottom rows show test accuracy. Models were trained on all tasks, in different training regimes (colors). Columns correspond to different models. Each run was repeated 10 times. For each repetition, models were tested at the epoch closest to the target at length 8; repetitions that never came within 0.1 of the target are excluded. We report the mean ± SEM over repetitions. **A**. Perceptual similarity. **B**. Conjunction errors. **C**. Semantic false memory (DRM), up to 12 items (longer lists leave no unstudied same-schema lures). **D**. Fan effect.

**Fig S15.**
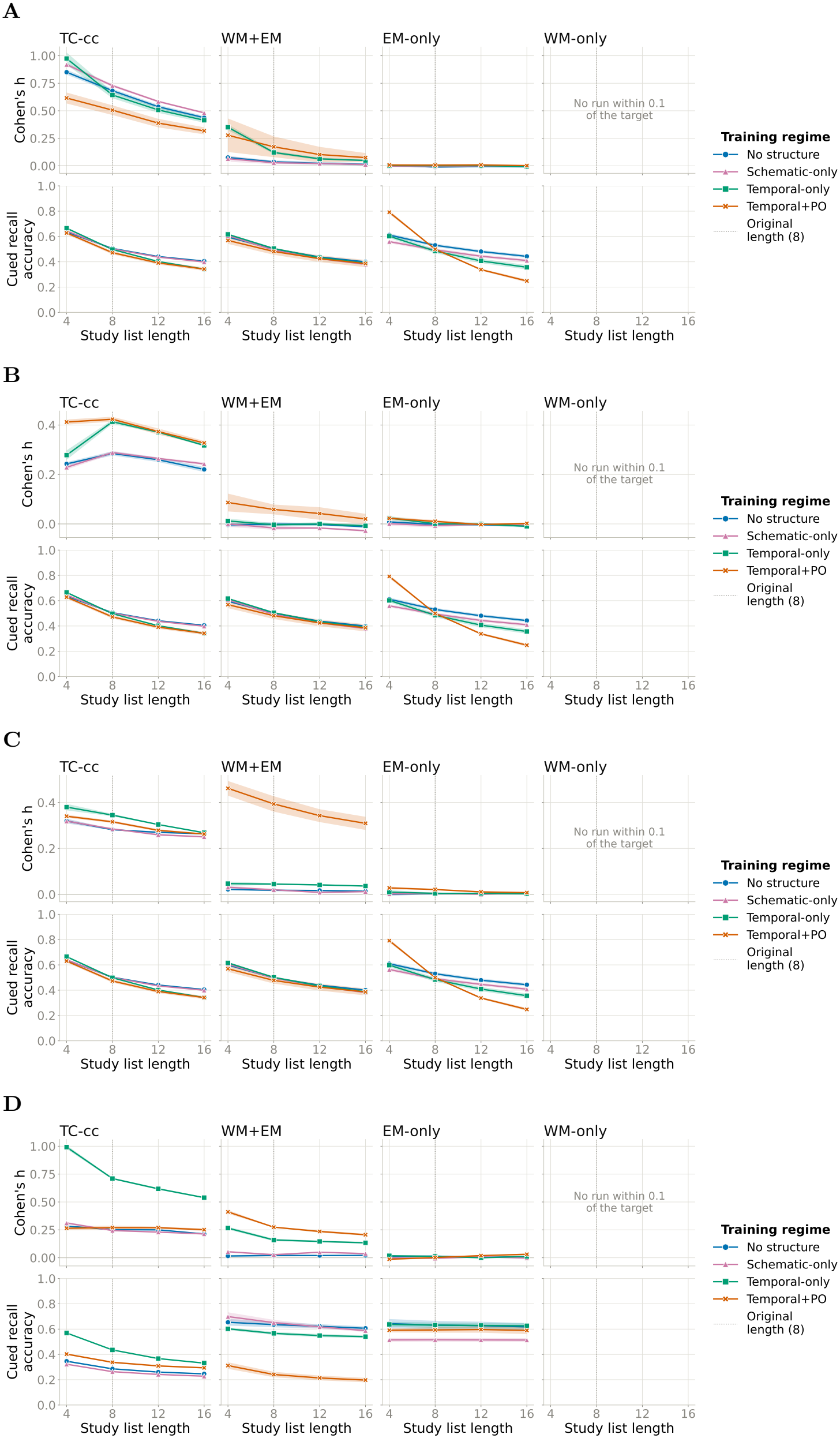
Effect of the study list length (2/2). Same as Fig S14. **A**. Primacy. **B**. Recency. **C**. Contiguity. **D**. Repetition.

**Fig S16.**
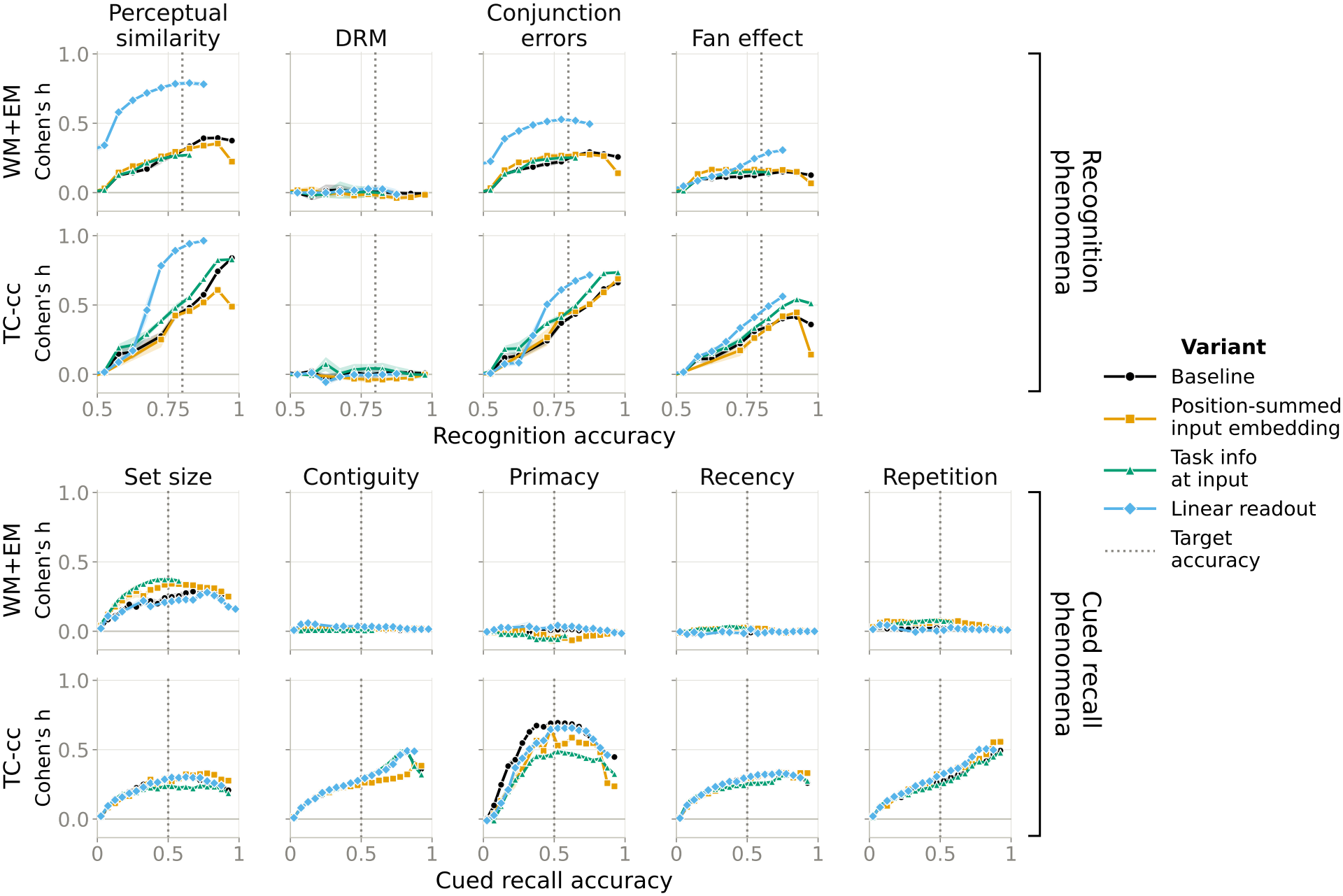
Effect sizes as a function of test accuracy for different input and readout components. WM+EM and TC-cc models (rows), trained on all tasks without input structure, where we vary input embedding and readout components. *Position-summed input embedding* : a learned position embedding is added to the embedding of each unmasked item, each sum is mapped by the same MLP, and the results are summed to produce the input embedding (baseline: concatenated item embeddings). *Task info at input* : the phase and query embeddings are added to the input instead (baseline: they are added to the memory output *h*_*t*_ before the readout). *Linear readout* : a linear layer (baseline: MLP readout). Columns correspond to different phenomena. We used the same binning procedure as in Fig S3.

**Fig S17.**
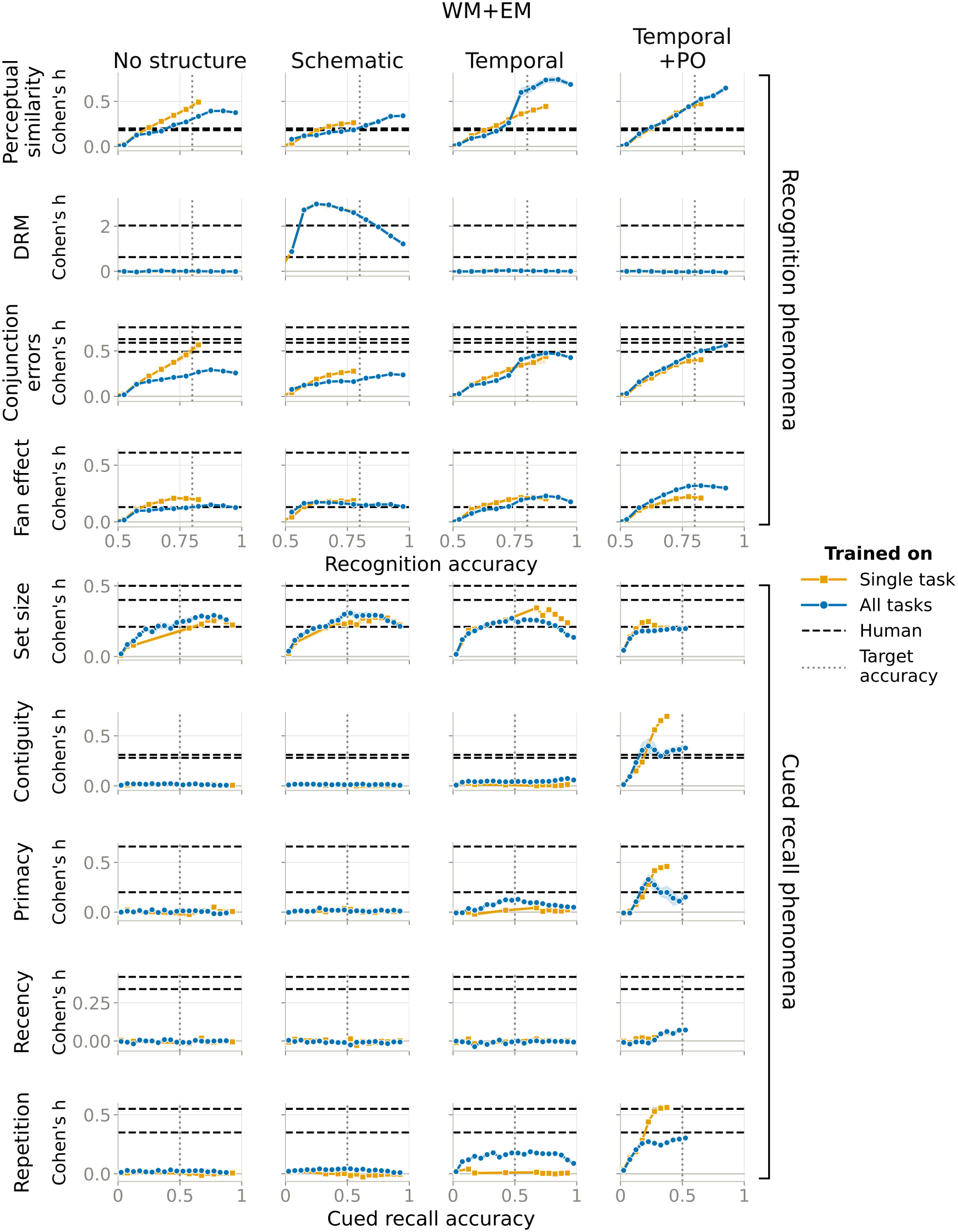
WM+EM model: effect sizes as a function of test accuracy, for single-task and multi-task training. Cohen’s *h* of each phenomenon (rows) during training of the WM+EM model, as a function of the test accuracy on the relevant task (recognition for top group, cued recall for bottom group). Columns correspond to different training regimes, and curves show models trained on the tested task only or on all tasks. We used the same binning procedure as in Fig S3.

**Fig S18.**
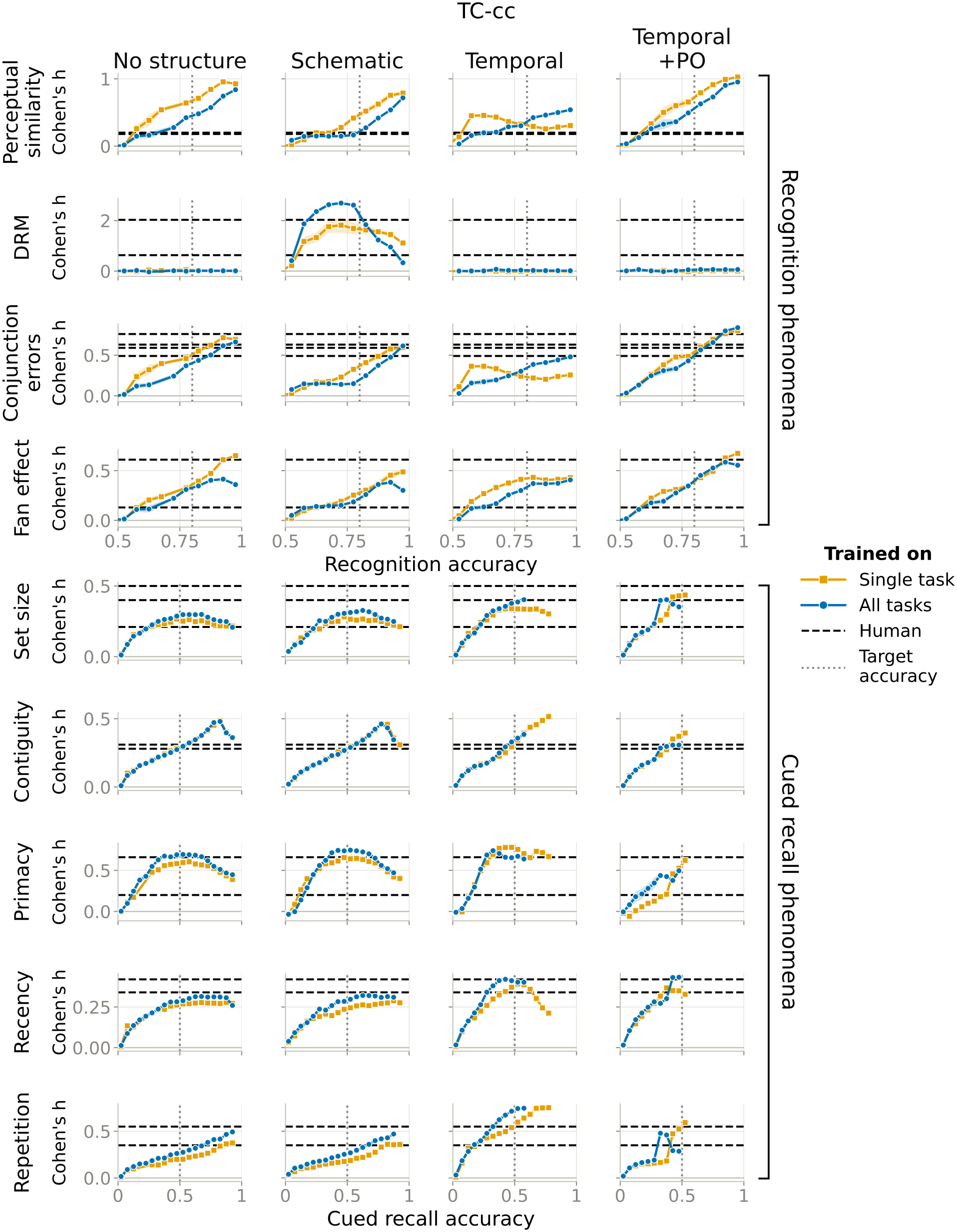
TC-cc model: effect sizes as a function of test accuracy, for single-task and multi-task training. Same procedure as in Fig S17 for the TC-cc model.

